# Peptide-HLA binding identifies heterogeneous antigen-specific memory natural killer targeting hepatitis B virus

**DOI:** 10.64898/2026.11.29.770041

**Authors:** Dishen Chen, Harout Ajoyan, Joshua Halpin, Brian Gloss, Joey Lai, David Zheng, David Bishop, Kavitha Gowrishankar, Mark W. Douglas, Thomas Tu, Jacob George, Golo Ahlenstiel, Scott Read

**Affiliations:** Blacktown Clinical School, Western Sydney University, Blacktown, NSW, 2148, Australia; Blacktown Hospital, WSLHD, Blacktown, NSW, 2148, Australia; Storr Liver Centre, The Westmead Institute for Medical Research and The University of Sydney; Children’s Cancer Research Unit, The Children’s Hospital, Westmead, NSW 2145, Australia; Sydney Medical School, Faculty of Medicine and Health, The University of Sydney, NSW 2006, Australia; The Children’s Hospital Westmead, Hawksbury Road and Hainsworth Street, Westmead, NSW, 2145, Australia; Westmead Research Hub, The Westmead Institute for Medical Research, The University of Sydney; Blood Transplant and Cell Therapies Program, Westmead Hospital, Westmead, NSW 2145, Australia; Centre for Cancer Research, Westmead Institute for Medical Research, Westmead, NSW 2145, Australia; Department of Haematology, Institute for Clinical Pathology and Medical Research, NSW Health Pathology, Westmead, NSW 2145, Australia; Department of Haematology, Westmead Hospital, Westmead, NSW 2145, Australia; School of Medical Science, Faculty of Medicine and Health, The University of Sydney, NSW 2006, Australia; Westmead Hospital, WSLHD, Westmead, NSW, 2145, Australia

**Keywords:** NK cell biology, NK cell memory response, Chronic HBV infection, Immune memory

## Abstract

**Background & Aims:** Natural killer (NK) cells can develop memory-like responses following viral exposure, but the mechanisms underlying antigen-specific NK cell responses to Hepatitis B virus (HBV) remain poorly defined. We aimed to characterise the phenotype, function and peptide-HLA-dependent recognition of HBV-specific memory NK cells following vaccination with HBV surface antigen (HBsAg) and in chronic HBV infection.

**Methods:** NK cells isolated from peripheral blood of HBV-vaccinated controls (VC) and individuals with chronic HBV infection (CHB) were studied using antigen-presenting cell and hepatocyte co-culture assays, peptide-HLA pentamers, 28-colour spectral flow cytometry, bulk RNA sequencing, and single-cell RNA sequencing with AbSeq surface-protein profiling.

**Results:** HBV surface antigen presentation significantly enhanced NK cell degranulation, target cell killing and proliferation in vaccinated controls, whereas NK cells from chronic HBV infection retained antigen-enhanced cytotoxicity but lacked enhanced proliferation. HLA-A*02:01-HBsAg pentamer-binding NK cells were detected in VC and CHB donors (mean 0.042% and 0.030% of NK cells, respectively), whereas HBV polymerase-binding NK cells were detected only in CHB donors (0.031%). Pentamer-binding NK cells were enriched in the liver, compared to blood, and displayed antigen-dependent broad phenotypic heterogeneity rather than a single conventional NKG2C-dominated memory phenotype. Single-cell profiling of NK cells from VC and CHB donors identified enrichment of antigen-specific cells within a CD94⁺ transitional population and shared immune activation and receptor signalling transcriptional programmes.

**Conclusions:** HBV exposure induces heterogeneous antigen-specific NK cell populations capable of peptide-HLA-associated recognition and recall responses. Compared to vaccination, chronic viral HBV infection preserves immediate antigen-associated cytotoxicity but results in impaired proliferative response to HBV antigen, supporting a distinct form of human NK cell memory beyond classical NKG2C-centred adaptive NK cells.

**Impact and implications:** Our findings provide functional, phenotypic and transcriptomic evidence that HBV exposure generates heterogeneous antigen-experienced NK cell populations capable of peptide-HLA-associated recognition, extending the concept of human NK cell memory beyond the classical NKG2C-dominated response. These findings are important for researchers and clinicians seeking to understand antiviral immunity in chronic HBV infection and beyond. The existing antigen-specific NK cell populations could potentially be harnessed or expanded for future NK cell-based immunotherapies.

**Graphical abstract:** 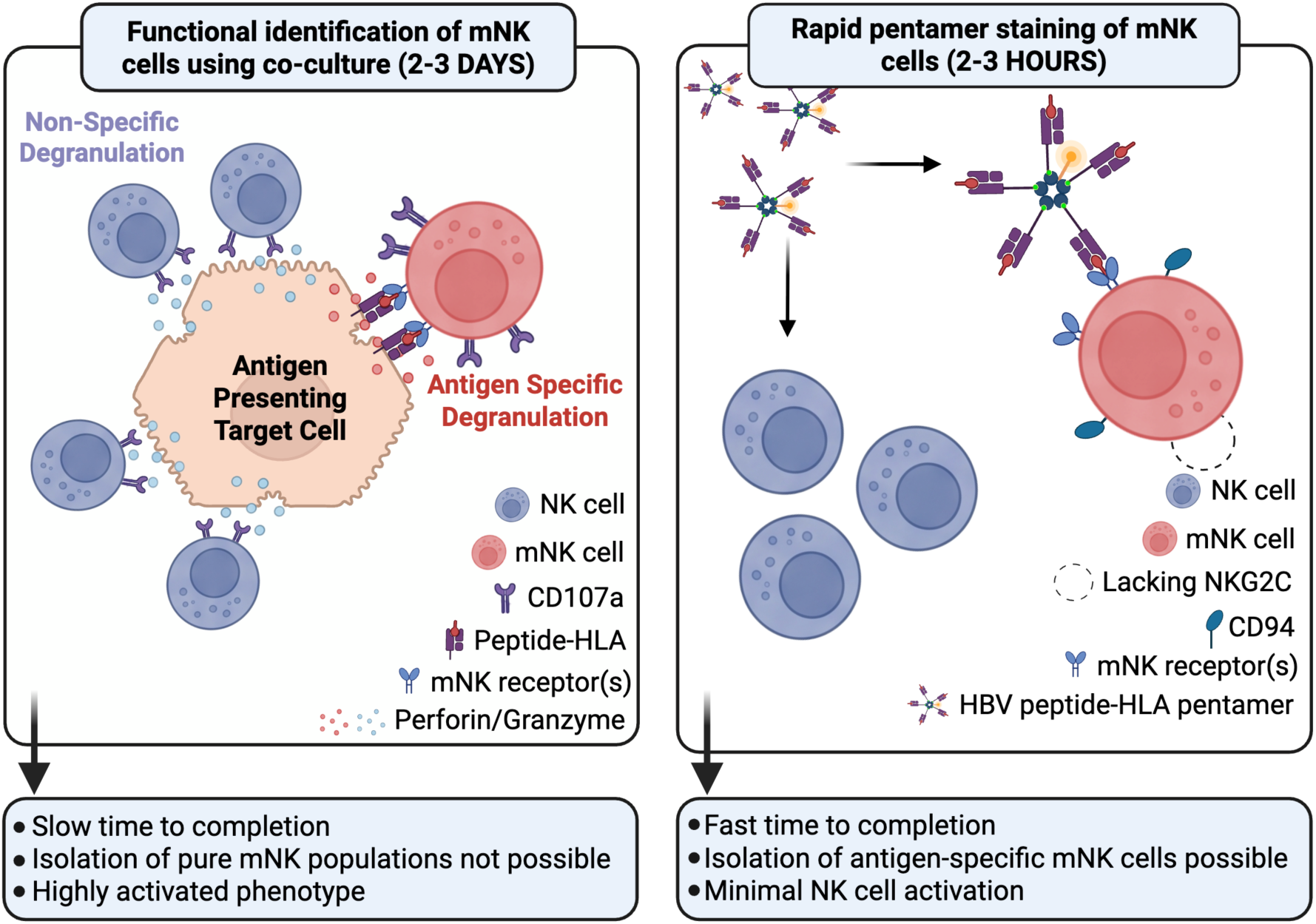

**Highlights:**

1. HBV antigen-specific memory NK cells show enhanced degranulation and target killing against previously encountered antigens.
2. CHB donors display impaired antigen-driven NK memory responses compared to VC donors.
3. Peptide-HLA pentamers reveal direct HLA-dependent HBV antigen recognition by NK cells.
4. HLA-binding memory NK cells preferentially occupy a CD94+ transitional state.

## Introduction

Chronic hepatitis B virus (HBV) infection, or “chronic hepatitis B” (CHB) remains a significant driver of liver cirrhosis and hepatocellular carcinoma^1, 2^ despite the availability of an effective vaccine and antiviral therapies^3, 4^. While nucleos(t)ide analogue therapies efficiently suppress viral replication, they rarely eliminate covalently closed circular DNA (cccDNA) or achieve durable hepatitis B surface antigen (HBsAg) loss, which is considered the hallmark of functional cure^5–7^. Nonetheless, progress is being made, with HBV-targeting antisense oligonucleotide therapies (*e.g.,* Bepirovirsen) achieving functional cure in ∼20% of patients with chronic hepatitis B^8^. To build on recent therapeutic advancements, it will be necessary to address immune exhaustion in CHB and define the distinct immune mechanisms by which HBV-infected cells are recognised and eliminated^9–11^.

Natural killer (NK) cells are traditionally classified as innate lymphocytes with the primary role of eliminating neoplastic and virus infected cells^12, 13^. In humans, NK cells comprise approximately 5–20% of peripheral blood lymphocytes but are substantially enriched in the liver, where they account for approximately 30–50% of intrahepatic lymphocytes^14, 15^. Following interaction with virus infected or otherwise stressed cells, NK cell killing is controlled by the cumulative signal derived from activating and inhibitory receptor signals, death receptors and target antibody opsonisation^16–18^. These functional properties position NK cells as important mediators of both antiviral control and immune-mediated liver injury during HBV infection^19–21^.

In recent years, numerous studies have shown that NK cells can acquire memory or memory-like properties following viral infection or vaccination^22–25^. In humans, cytomegalovirus (CMV)-associated adaptive NK cells provide a well-characterised example of long-lived NK cell reprogramming, often involving NKG2C expansion, altered DNA methylation and activation profiles^26, 27^. These observations raise the possibility that NK cells do not rely solely on non-specific stress recognition but also participate in more selective recall-like memory responses under defined antigenic conditions.

Evidence of HBV-associated NK cell memory is incomplete. Studies by us ^24^ and others^28, 29^ have identified KLRG1^+^ and CD49a^+^ NK cell populations that exhibit heightened functional responses to HBV antigen-presenting targets for which there is exposure history^24, 29^. Nonetheless, the mechanisms underlying these antigen-specific responses remain unclear. In particular, it is not established whether HBV-specific NK cells recognise viral antigens indirectly through antigen-presenting cells, HLA-dependent peptide presentation engagement with partner receptors such as killer cell immunoglobulin-like receptors (KIRs), or through accessory cytokine signals within the hepatic immune environment ^30–33^.

Building on our previous work, this study aims to define the phenotype and functional capability of HBV-specific memory NK cells (mNKs) in healthy individuals vaccinated with hepatitis B surface antigen (HBsAg) and patients with CHB using functional outputs and novel pentamer-based methods to identify and characterise antigen-specificity. Using bulk and single-cell RNA sequencing (scRNA-Seq), multi-parameter flow cytometry and co-culture studies with defined antigens and HBV infection, we demonstrate enhanced functional responses to viral antigen presentation and identify unique functional and phenotypic traits that provide mechanistic insights into mNK cell antigen recognition. These data provide an essential foundation and building block for future mNK cell-based therapies and immune-enhancing approaches focusing on achieving a functional cure, or striving further, complete viral eradication.

## Materials and methods

### Sample collection

HBV-vaccinated controls (VCs), individuals with resolved HBV infection or CHB were recruited from Blacktown and Westmead Hospitals, Sydney, Australia. Peripheral blood of these patients was collected as approved by the Human Research Ethics Committee (HREC) during routine clinical visits (HREC/15/WMEAD/11), and liver tissue was obtained from HBV-vaccinated individuals undergoing bariatric surgery or hepatectomy and from HBV-infected individuals undergoing hepatectomy for hepatocellular carcinoma (HREC/15/WMEAD/11, HREC/17/WMEAD/552). Peripheral blood and liver tissue samples were obtained from separate, unpaired donor cohorts. All peripheral blood and liver tissue donors were confirmed to be HLA-A*02-positive by flow cytometry. All participants provided written informed consent prior to enrolment. Characterisation of participants can be viewed in Table 1.

**Table 1.**
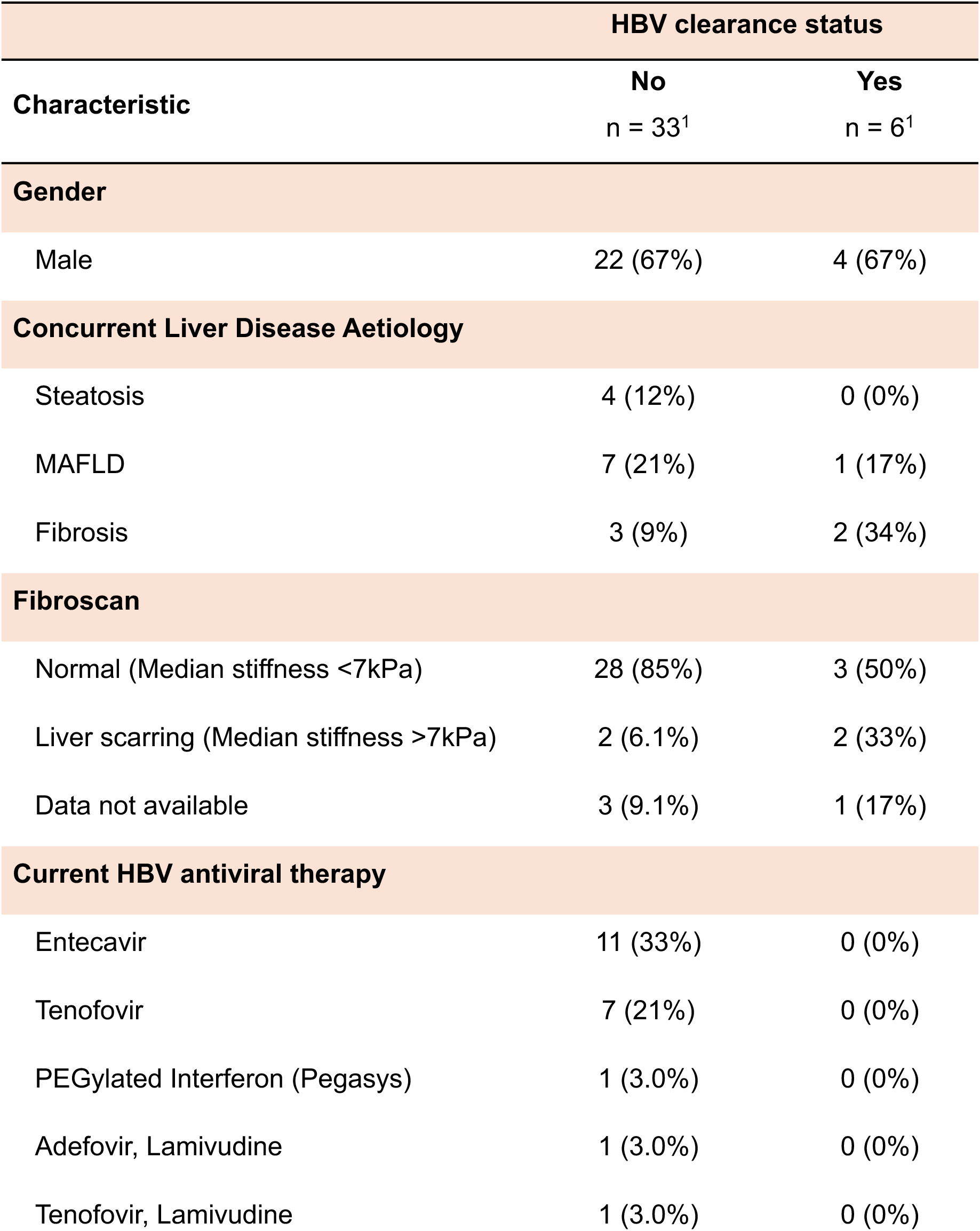
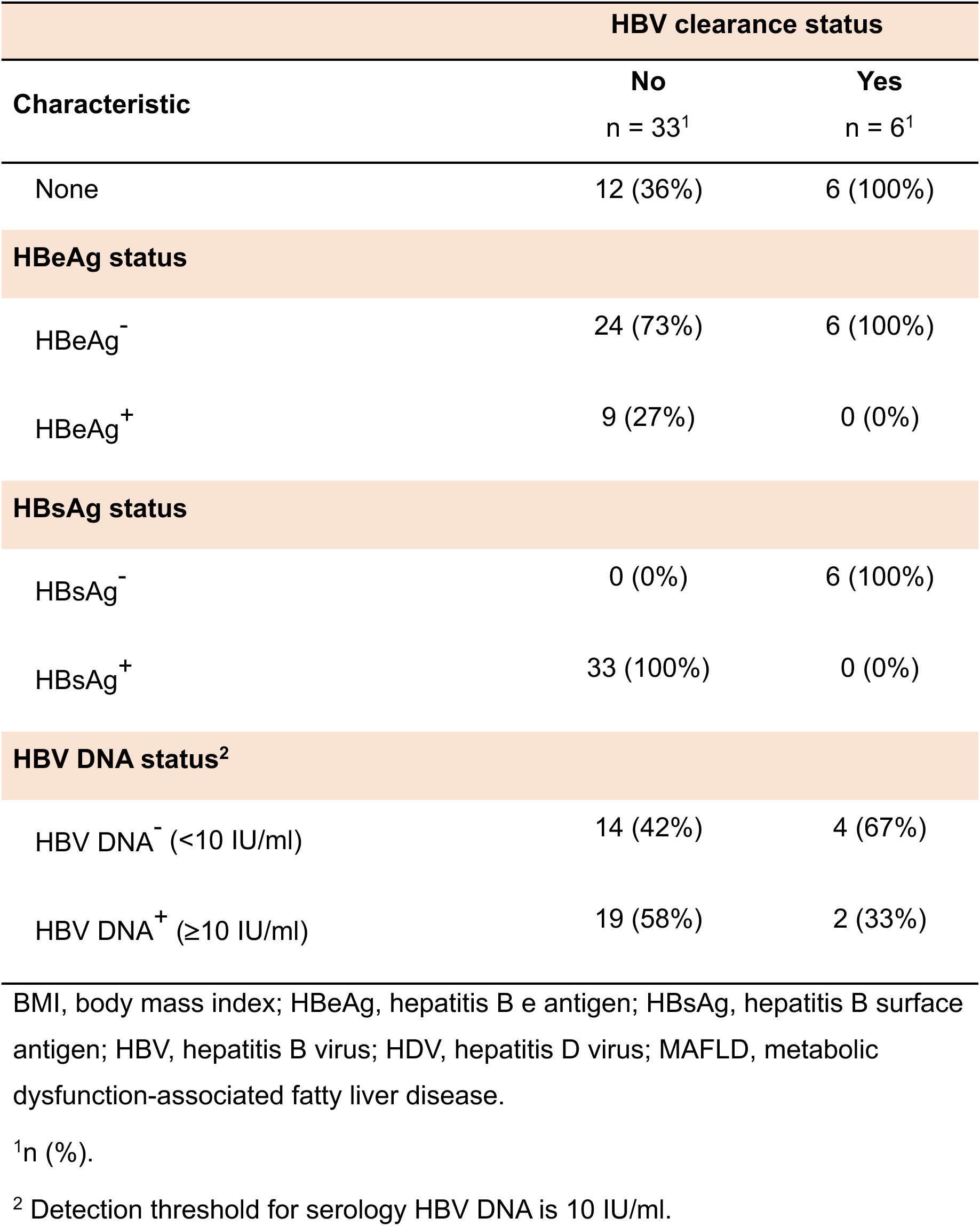
Clinical Characteristics of HLA-A*02-positive HBV chronic infection patients stratified by HBV infection clearance status.

|  | **HBV clearance status** |  |
| **Characteristic** | **No**<br>n = 33<sup>1</sup> | **Yes**<br>n = 6<sup>1</sup> |
|---|---|---|
| **Gender** |  |  |
| Male | 22 (67%) | 4 (67%) |
| **Concurrent Liver Disease Aetiology** |  |  |
| Steatosis | 4 (12%) | 0 (0%) |
| MAFLD | 7 (21%) | 1 (17%) |
| Fibrosis | 3 (9%) | 2 (34%) |
| **Fibroscan** |  |  |
| Normal (Median stiffness <7kPa) | 28 (85%) | 3 (50%) |
| Liver scarring (Median stiffness >7kPa) | 2 (6.1%) | 2 (33%) |
| Data not available | 3 (9.1%) | 1 (17%) |
| **Current HBV antiviral therapy** |  |  |
| Entecavir | 11 (33%) | 0 (0%) |
| Tenofovir | 7 (21%) | 0 (0%) |
| PEGylated Interferon (Pegasys) | 1 (3.0%) | 0 (0%) |
| Adefovir, Lamivudine | 1 (3.0%) | 0 (0%) |
| Tenofovir, Lamivudine | 1 (3.0%) | 0 (0%) |
|  | **HBV clearance status** |  |
| **Characteristic** | **No**<br>n = 33<sup>1</sup> | **Yes**<br>n = 6<sup>1</sup> |
| None | 12 (36%) | 6 (100%) |
| **HBeAg status** |  |  |
| HBeAg<sup>-</sup> | 24 (73%) | 6 (100%) |
| HBeAg<sup>+</sup> | 9 (27%) | 0 (0%) |
| **HBsAg status** |  |  |
| HBsAg<sup>-</sup> | 0 (0%) | 6 (100%) |
| HBsAg<sup>+</sup> | 33 (100%) | 0 (0%) |
| **HBV DNA status<sup>2</sup>** |  |  |
| HBV DNA<sup>-</sup> (<10 IU/ml) | 14 (42%) | 4 (67%) |
| HBV DNA<sup>+</sup> (≥10 IU/ml) | 19 (58%) | 2 (33%) |

BMI, body mass index; HBeAg, hepatitis B e antigen; HBsAg, hepatitis B surface antigen; HBV, hepatitis B virus; HDV, hepatitis D virus; MAFLD, metabolic dysfunction-associated fatty liver disease.
<sup>1</sup>n (%).
<sup>2</sup> Detection threshold for serology HBV DNA is 10 IU/ml.

Peripheral blood mononuclear cells (PBMCs) were isolated by Ficoll density-gradient centrifugation and either used fresh or cryopreserved until analysis. NK cells, CD19⁺ B cells and CD14⁺ monocytes were isolated from PBMCs by magnetic bead separation according to the manufacturer’s protocol (Miltenyi Biotec, Bergisch Gladbach, Germany). Hepatic mononuclear cells were isolated from liver tissue and processed for flow cytometric analysis.

For detailed descriptions of all materials and methods, please refer to the Supplementary Materials.

## Results

### HBV antigen presentation enhances target-specific NK cell degranulation, target cell killing and proliferation

To assess whether HBV antigen presentation enhances NK cell effector function, NK cells from vaccinated controls (VC; n = 6) and individuals with chronic HBV infection (CHB; n = 6) were co-cultured with autologous B cells, monocyte-derived dendritic cells (moDCs), or human hepatoblastoma cell line HepG2-NTCP (HepG2 cells expressing the HBV binding receptor NTCP)^34^ as a hepatocyte-like target. B cells and moDCs were pulsed with HBsAg or HBcAg, while HepG2-NTCP cells were transfected with the corresponding HBV antigens. NK cell degranulation and target cell killing were then assessed by flow cytometry (Fig. 1A). In VC donors, HBsAg presentation by B cells, moDCs, and HepG2-NTCP cells significantly increased the proportion of CD107a⁺ degranulating NK cells and enhanced target cell killing compared with the no-antigen NC group and HBcAg-presenting targets (Fig. 1B, C). In contrast, NK cells from CHB donors showed significantly increased degranulation and target cell killing in response to all three target cell systems presenting either HBsAg or HBcAg when compared with the NC target cell group pulsed with PBS. No significant difference was observed between HBsAg- and HBcAg-induced responses in CHB donors across the three models. When comparing degranulation and killing between VC and CHB donors, a consistently stronger degranulation response, not killing efficiency, was observed in CHB donors against HBcAg-presenting targets. Such heightened response was not demonstrated in CHB donors against HBsAg-presenting targets.

**Fig. 1.**
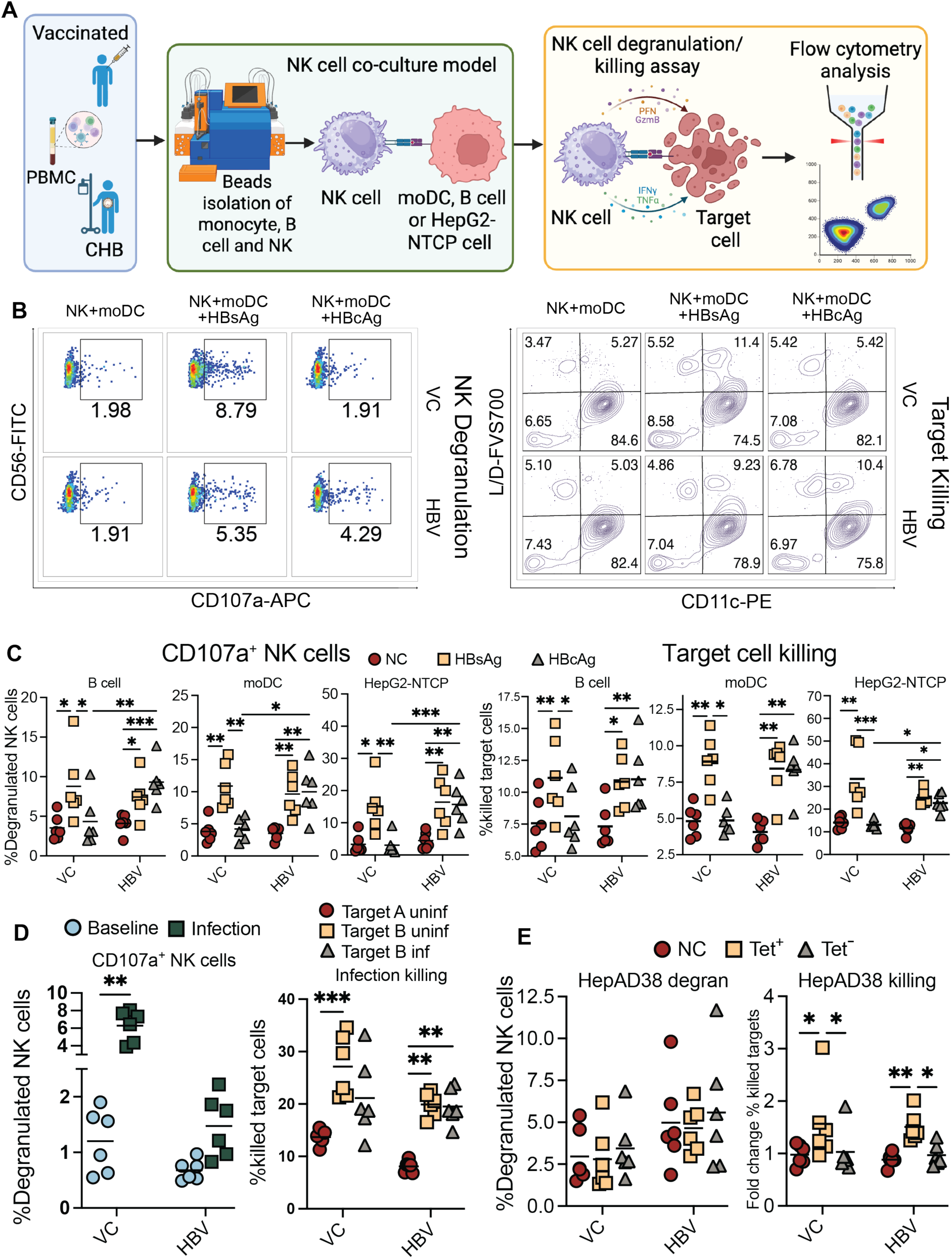
HBV antigen exposure induces antigen-specific NK cell effector and proliferative responses in vaccinated healthy controls (VC) and patients with chronic hepatitis B (CHB). (A) Experimental workflow. PBMCs from HBV-vaccinated donors and patients with CHB were separated by magnetic bead isolation into NK cells and autologous target cell populations. NK cells were co-cultured with autologous B cells, monocyte-derived dendritic cells (moDCs), or HepG2-NTCP hepatocyte targets presenting HBV antigens, followed by assessment of NK cell degranulation, target cell killing, proliferation, flow cytometric analysis and, where indicated, cell sorting for transcriptomic analysis. (B) Representative flow cytometry plots showing NK cell degranulation, measured by CD107a expression, and target cell killing following co-culture with no-antigen negative-control (NC), HBsAg- or HBcAg-presenting targets. (C) Quantification of NK cell degranulation (top) and target cell killing (bottom) following co-culture with autologous B cells, moDCs or HepG2-NTCP cells in VC and CHB donors (n=6). B cells and moDCs were pulsed with HBsAg or HBcAg, whereas HepG2-NTCP cells were transfected with the corresponding HBV antigens. (D) NK cell responses against an HBV-infected HepG2-NTCP model. HBV infection-naïve HepG2-NTCP cells (Target A) were mixed with the HBV infection culture (Target B), which contained both infected and uninfected cells, before co-culture with NK cells. Degranulation is shown as baseline (NK cell-only control) and NK cells co-cultured with the HBV-infection culture mixture containing both Target A and Target B, while killing is shown separately for uninfected Target A cells, the uninfected fraction of Target B, and the infected fraction of Target B. (E) NK cell degranulation and target cell killing against HepAD38 stable cells under NC (Regular HepG2-NTCP cells control), Tet^+^(with addition of tetracycline) and Tet^−^ (without addition of tetracycline) conditions. Tet^+^ cells predominantly expressed HBsAg, whereas Tet^−^ conditions supported production of infectious HBV virions. Mann-Whitney U tests were performed to measure the statistical significance of the paired groups. *p<0.05, **p<0.01, ***p<0.001.

We next assessed NK cell functional responses using an HBV-infected HepG2-NTCP model with an infection efficiency of ∼60%. Because this model contains both infected and uninfected cells that share the same media, we added an uninfected HepG2-NTCP control to the co-culture (Target A) to determine whether soluble factors present during the 5-day infection (e.g., pseudovirus, cytokines, etc.) influence NK cell killing. A significant increase in degranulation was observed only in the infection group (NK cell co-cultured with infection HepG2-NTCP) of the VC cohort, not in the CHB cohort, compared to the baseline control (Fig. 1D, left). In both cohorts, both infected and uninfected cells from the infection pool (Target B) were preferentially killed compared to the Target A spike-in cells. Interestingly, no difference in killing was observed between Target B cell populations, suggesting that bystander infection can stimulate killing of uninfected cells (Fig. 1D, right).

NK cells were also co-cultured with the stable HBV-transfected HepAD38 cell line that consistently secretes HBsAg and infectious virus (absent tetracycline; Tet^−^) or HBsAg alone (plus tetracycline; Tet^+^). Unlike acute HBV infection, NK cell degranulation against HepAD38 targets remained unaffected (Fig. 1E), while only Tet^+^ HepAD38 cells expressing HBsAg demonstrated a modest but significant increase in killing compared with NC and Tet^−^ conditions.

NK cell proliferative responses to previously encountered HBV antigens were also assessed using CellTrace Violet staining prior to co-culture with HBsAg/HBcAg-presenting targets moDCs or HepG2-NTCP cells. Quantitative analysis of division index and percentage of divided NK cells following 10 days post-proliferation demonstrated that HBsAg-pulsed moDCs and HepG2-NTCP cells significantly increased the NK cell division index and the percentage of divided NK cells in VC donors (Fig. S1). HBcAg did not induce proliferation in VC donors. Conversely, NK cells from CHB individuals showed no enhancement in NK cell proliferation regardless of cell target or viral antigen (Fig. S1).

### NK cell antigen-specific responses display a conserved transcriptomic profile compared to generic antigen-nonspecific responses

mNK cells targeting different viruses demonstrate significant phenotypic diversity (Table S2), but it remains unclear whether the signalling underlying their functional responses are nonetheless shared. To define mNK cell responses targeting different viral antigens and antigen-presenting cells, NK cells from three HBV & SARS-CoV-2 vaccinated donors were co-cultured with moDCs or HepG2-NTCP target cells pulsed with HBsAg, SARS-CoV-2 spike protein (Cov2Spk) or no-antigen control. Degranulating (CD107a⁺) and non-degranulating (CD107a⁻) cells were fluorescence-activated cell sorting (FACS)-sorted and profiled by SMART-seq to transcriptionally characterise different memory responses based on activation status. K562 cells were additionally included as a degranulation-positive control representing antigen-nonspecific NK cell activation, resulting in a total of 42 sorted NK cell populations (Fig. 2A).

**Fig. 2.**
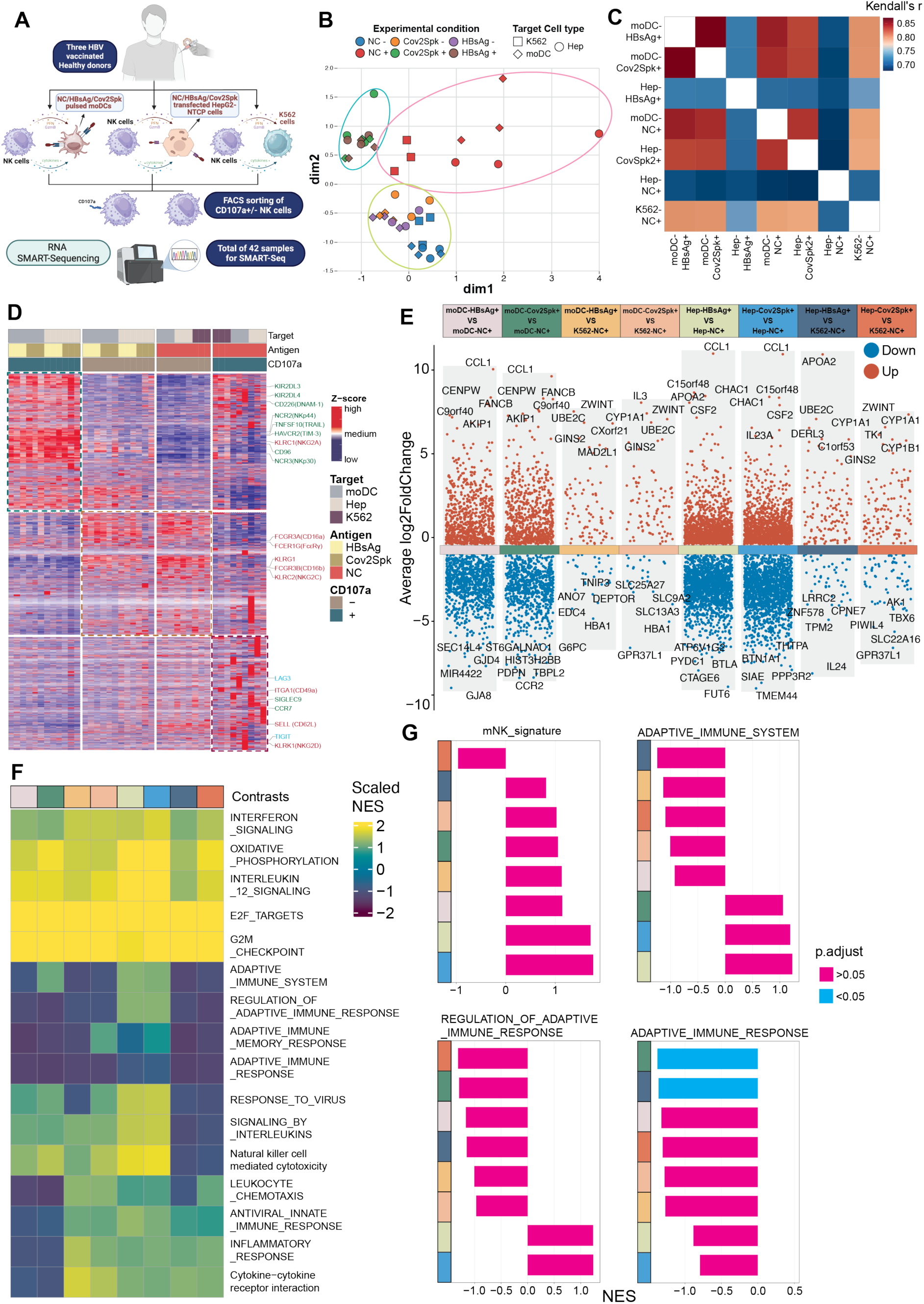
Antigen-specific NK cell responses exhibit a conserved transcriptional profile distinct from antigen-nonspecific activation. (A) Experimental workflow. NK cells from three HBV & SARS-CoV-2 vaccinated donors were co-cultured with HBsAg-, SARS-CoV-2 spike protein (Cov2Spk)- or negative control (NC)-treated moDCs or HepG2-NTCP cells. CD107a⁺ and CD107a⁻ NK cells were FACS-sorted for SMART-seq profiling; K562-stimulated NK cells served as an antigen-nonspecific degranulation control, generating 42 sorted populations. (B) Multidimensional scaling (MDS) of transcriptomic profiles according to antigen, target cell type and CD107a status. (C) Kendall’s correlation matrix comparing transcriptional similarity between degranulating NK cell populations across experimental conditions. (D) Heatmap of differentially expressed genes showing separation of antigen-specific CD107a⁺ responses from baseline and K562-associated antigen-nonspecific responses. Selected mNK cell-associated, top differentially expressed NK functional markers and exhaustion markers are annotated in red, green and blue, respectively. (E) Volcano plots of representative pairwise comparisons between antigen-nonspecific NC, antigen-specific, and K562-induced responses. Color blocks above the volcano plots represents different pairwise comparisons, that also represents the different pairwise comparisons indicated in the two figure panels below. (F) Gene set enrichment analysis across selected comparisons demonstrating enrichment of cell cycle, immune activation and cellular metabolism pathways. (G) Normalised enrichment scores (NES) for the curated mNK cell signature and adaptive immune-related pathways across comparisons.

Multidimensional scaling (MDS) analysis showed clear separation of samples according to experimental condition and target cell system (Fig. 2B). Importantly, CD107a⁺ NK cell populations triggered by HBsAg- or Cov2Spk-presenting moDCs and HepG2-NTCP cells clustered separately from control CD107a^+^ as well as CD107a⁻ populations, suggesting that memory responses exert a distinct transcriptional profile. Differential gene expression analysis was performed across 19 pairwise comparisons (Table S1), demonstrating robust transcriptional responses during degranulation (CD107a^+^ vs CD107a^-^). Nonetheless, transcriptomic programs elicited by degranulating NK cells in response to different viral antigens and different target cells were strikingly similar, as demonstrated by the similarity matrix shown in Fig. 2C.

Unsupervised clustering of differentially expressed genes (DEGs) further separated NK cell populations according to antigen stimulus and degranulation status, demonstrating a conserved antigen-specific transcriptional response (upper left block) distinct from the non-specific degranulation response elicited in the absence of antigen (lower right block) (Fig. 2D). Enriched transcripts included adaptive NK cell markers (Table S2, highlighted in red), top DEGs related to NK cell function for antigen-specific NK cell response (highlighted in green), exhaustion markers (highlighted in blue) and several genes associated with HLA-binding, including killer cell immunoglobulin-like receptors KIR2DL3 and KIR2DL4. In contrast, the expression of NKG2C and KLRG1, two well-documented mNK cell markers^24, 26, 35^, was diminished among antigen-responsive samples.

Across comparisons between antigen-specific, baseline, and K562-induced antigen-nonspecific responses, volcano plots identified several genes that repeatedly appeared among the most highly expressed features, including CCL1, CENPW, AKIP1, UBE2C, ZWINT, CYP1A1, and GINS2 (Fig. 2E). These genes were among the most consistently altered transcripts across multiple comparisons and are genes associated with chemokine signalling, cell cycle regulation, and cellular activation. Gene set enrichment analysis (GSEA) to assess coordinated pathway activation demonstrated the activation of pathways related to cell division (E2F targets, G2M Checkpoint) among all antigen-specific responses compared to baseline and antigen-nonspecific responses (Fig. 2F). Broad immune response pathways such as interferon and IL-12 signalling, as well as oxidative phosphorylation were also uniformly enriched across all antigen-specific responses (Fig. 2F), suggesting that memory responses are shared across different antigens. Minimal enrichment was observed in both curated mNK genes (Table S2, mNK signature) and classical adaptive/memory immune response pathways (Fig. 2F&G)

### NK cells recognise antigen in an HLA-dependent manner and are associated with clinical and virological features of chronic hepatitis B

Transcriptomic features of degranulating mNK cells highlight an enrichment in HLA-binding genes. To investigate whether NK cells directly recognise HLA-presented HBV antigens, HLA-A*02^+^ PBMCs from VC donors (n=13) and CHB patients (n=39) were treated with HLA-A*02:01 pentamers loaded with HBV-derived peptides (HBsAg or HBV polymerase; HBpolAg). Following exclusion of non-viable cells, NK cells were identified as CD3^−^CD56^+^ cells and T cells as CD3^+^CD56^−^ cells (Fig. 3A).

**Fig. 3.**
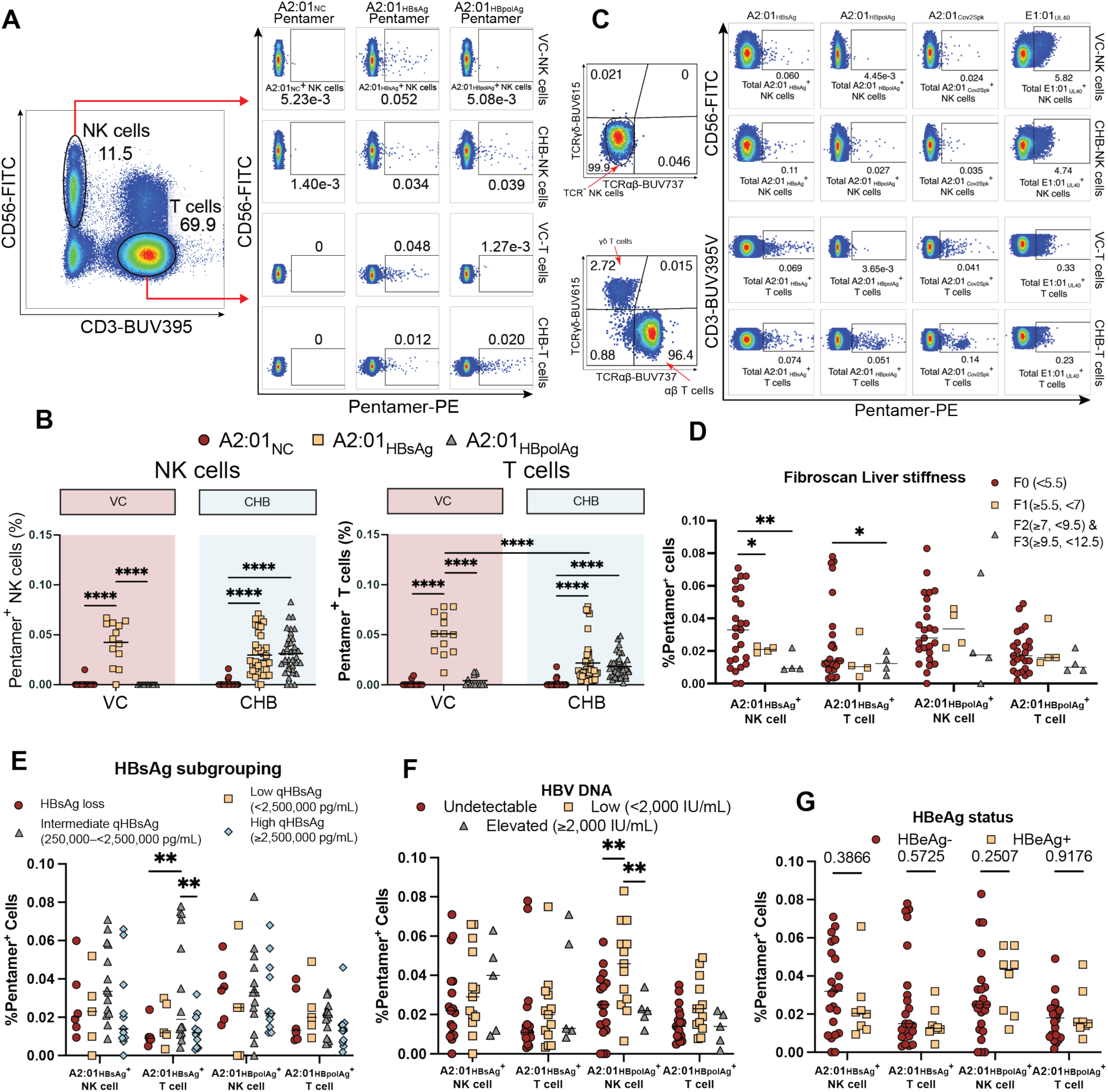
HLA-A*02-restricted HBV antigen-binding NK cells are associated with clinical and virological features of chronic HBV infection. (A) Representative gating strategy for identification of NK cells (CD3⁻CD56⁺) and T cells (CD3⁺CD56⁻) from PBMCs, followed by assessment of A2:01 negative-control (NC), A2:01HBsAg and A2:01HBpolAg pentamer binding in vaccinated controls (VC) and patients with chronic hepatitis B (CHB). (B) Frequencies of A2:01_NC_-, A2:01_HBsAg_- and A2:01_HBpolAg_-binding NK and T cells in HLA-A*02-positive VC donors (n=13) and patients with CHB (n=39). (C) Representative expanded flow cytometry analysis incorporating TCRαβ and TCRγδ to confirm the absence of TCR expression within the NK cell gate, together with representative A2:01_HBsAg_, A2:01_HBpolAg_, A2:01_Cov2Spk_ and E1:01_UL40_ pentamer staining in NK and T cells. (D) Frequencies of A2:01HBsAg- and A2:01HBpolAg-binding NK and T cells stratified by FibroScan liver stiffness category. (E) Pentamer-binding NK and T cell frequencies stratified by quantitative serum HBsAg level as HBsAg loss, low qHBsAg (<250,000 pg/mL), intermediate qHBsAg (250,000–<2,500,000 pg/mL), or high qHBsAg (≥2,500,000 pg/mL). (F) Pentamer-binding NK and T cell frequencies stratified by HBV DNA level as undetectable, low-level detectable (<2,000 IU/mL), or elevated (≥2,000 IU/mL). (G) Pentamer-binding NK and T cell frequencies according to HBeAg status. Two-way ANOVA were performed to measure the statistical significance of the unpaired groups. *p<0.05, **p<0.01, ****p<0.0001.

Consistent with antigen exposure history, A2:01_HBsAg_ pentamer-binding T cells were detected in both HBsAg-vaccinated VC donors and patients with CHB, whereas A2:01_HBpolAg_ pentamer-binding T cells were only detected in patients with CHB (Fig. 3A&B). Similarly, A2:01_HBsAg_-binding NK cells were detected in both VC donors and patients with CHB, representing mean frequencies of 0.042% and 0.030% of total NK cells, respectively (Fig. 3A&B). In contrast, A2:01_HBpolAg_-binding NK cells were observed exclusively in patients with CHB, with a mean frequency of 0.031%.

To exclude the possibility that NK cell pentamer-binding was due to contaminating T cells, the pentamer assay was repeated using an expanded flow cytometry panel incorporating T cell receptor (TCR)αβ and TCRγδ (Fig. 3C). NK cells were gated as CD3^−^CD56^+^ cells and demonstrated complete absence of both TCRαβ and TCRγδ expression, whereas conventional αβ and γδ T cell populations were readily identified within the CD3^+^ population. TCR-negative NK cells bound A2:01_HBsAg_ and A2:01_HBpolAg_ pentamers as well as Cov2Spk-derived peptide (A2:01_Cov2Spk_) and HLA-E*01-UL40 pentamers, demonstrating broad antigen recognition across previously experienced antigens (Fig. 3C).

We next investigated whether the frequencies of HBV pentamer-binding NK and T cells were associated with HBV serology results and clinical measures of liver disease in the 39 HLA-A*02-positive patients. As summarised in **Table 1**, the cohort comprised 33 patients with persistent HBsAg and six individuals with HBsAg clearance. Among the non-cleared patients, 21/33 (64%) were receiving antiviral therapy, 9/33 (27%) were HBeAg-positive, and 19/33 (58%) had detectable HBV DNA, compared with 2/6 (33%) of the HBsAg-cleared group. The abundance of HBV pentamer^+^ NK and T cells was found to be associated with various clinical measures of liver disease among patients with CHB. Notably, A2:01_HBsAg_^+^ NK cell frequency decreased as liver fibrosis worsened, with significant differences observed between F0 and F1 and between F0 and F2/F3 categories (Fig. 3D). A reduction in A2:01_HBsAg_^+^ T cells was also observed with increasing stiffness category (p<0.05).

Pentamer binding was next examined according to HBsAg plasma concentration, HBV DNA concentration and HBeAg status groupings. No clear trend was observed based on HBsAg concentration (Fig. 3E). However, A2:01_HBpolAg_^+^ NK cells were significantly elevated among patients with undetectable or low-level detectable HBV DNA (<2,000 IU/ml) compared to those with high viral loads ≥2,000 IU/ml (Fig. 3F). A similar correlation was observed when comparing A2:01_HBpolAg_^+^ NK cell frequency with HBV DNA concentration (Fig. S2). No differences were observed in HBV pentamer binding based on HBeAg status (Fig. 3G).

### HBV antigen-recognising NK cells display distinct phenotypic features in peripheral blood and liver

SMART-seq identified a handful of biologically relevant markers that were transcriptionally altered during antigen-specific degranulation (Fig. 4A). To further characterise the phenotype of antigen-specific NK cells, a 28-colour flow cytometry panel was generated including markers identified during antigen-specific degranulation (*e.g.,* NKp44, NKG2A, KIR2DL4; Fig. 4A), mNK-associated markers (*e.g.,* NKG2C, Table S3) and exhaustion markers (*e.g.,* LAG3). HBV antigen pentamers A2:01_HBsAg_, A2:01_HBcAg_ and A2:01_HBpolAg_ were also included to assess activation, exhaustion, and tissue regulatory properties of antigen-specific NK cells in peripheral blood (pbNK) and liver (hepatic NK cells [hNK]) from VC donors and CHB subjects . Following identification of live CD45⁺CD3⁻CD56⁺ NK cells (Fig. 4B), pentamer^+^ and pentamer^-^ NK cells were gated and exported for downstream bioinformatics analysis using the R language. Moreover, single positive NK cell populations for all additional markers were also quantified and compared across the four cohorts of samples.

**Fig. 4.**
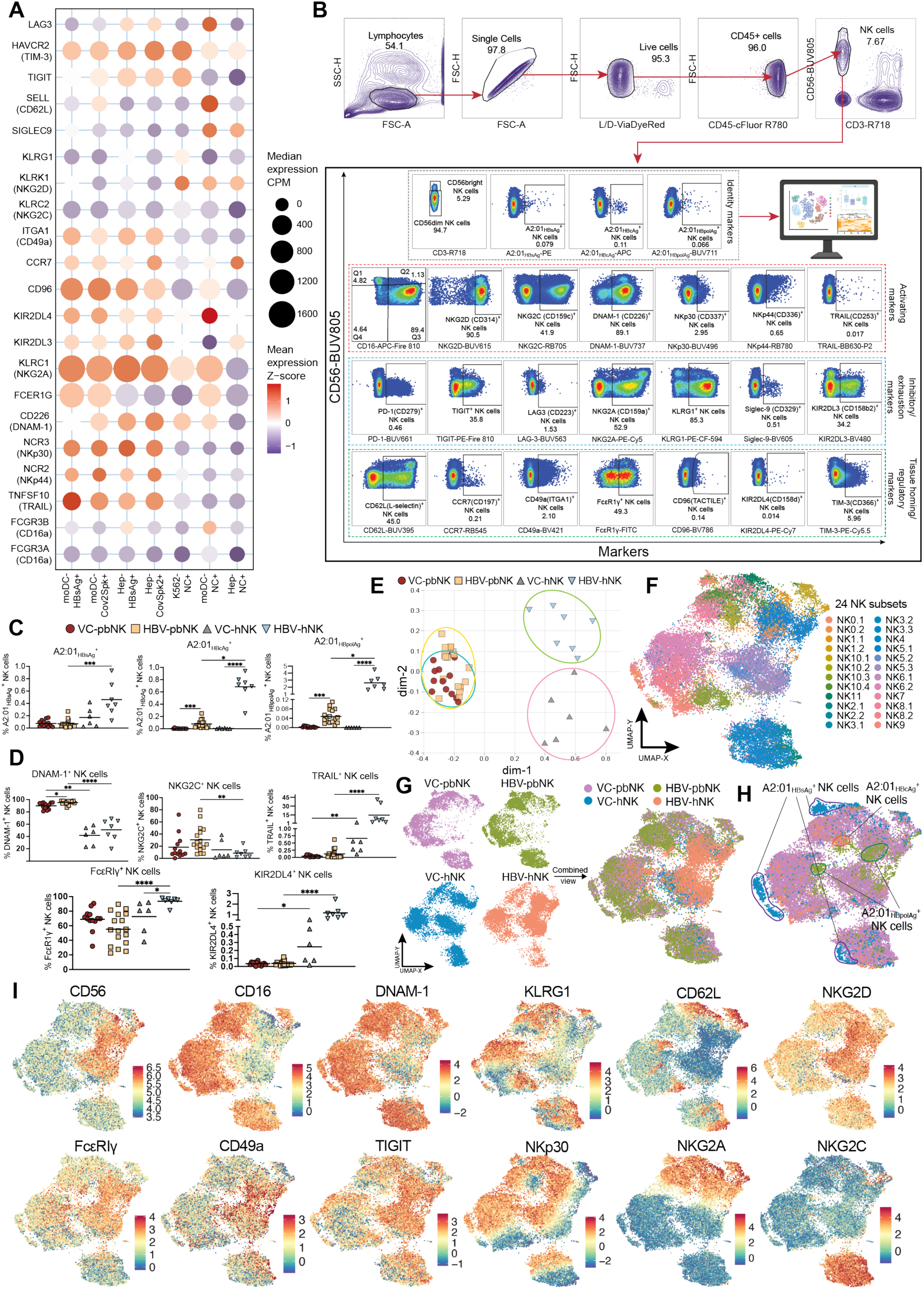
Phenotypic characterisation of HBV antigen-specific NK cells in peripheral blood and liver. (A) Selected genes identified by SMART-seq as transcriptionally distinct for antigen-specific NK cell response are incorporated into a 28-colour spectral flow cytometry panel together with established mNK cell markers, exhaustion-associated markers and HLA-A*02:01 pentamer for HBsAg, HBcAg and HBpolAg. (B) Representative gating strategy for identification of live CD45⁺CD3⁻CD56⁺ NK cells and subsequent discrimination of HBV pentamer-positive and pentamer-negative NK cell populations for downstream analysis. (C) Frequencies of A2:01_HBsAg_⁺, A2:01_HBcAg_⁺ and A2:01_HBpolAg_⁺ NK cells in peripheral blood NK cells (pbNK) and hepatic NK cells (hNK) from vaccinated controls (VC; pbNK, n=13; hNK, n=6) and HBV-infected donors (HBV; pbNK, n=17; hNK, n=7). (D) Frequencies of NK cells expressing phenotypic markers of DNAM-1, NKG2C, TRAIL, FcεRIγ and KIR2DL4. (E) Multidimensional scaling of NK cell phenotypes across the four sample groups. (F) Unbiased clustering identified 24 NK cell subclusters highlighted on UMAP plot. (G) UMAP representation of NK cells according to tissue origin and disease status. (H) UMAP demonstrating clustering of A2:01_HBsAg_⁺, A2:01_HBcAg_⁺ and A2:01_HBpolAg_⁺ NK cells. (I) Feature plot showing marker expression intensity across UMAP. Kruskal-Wallis tests were performed to measure the statistical significance of the unpaired groups. *p<0.05, **p<0.01, ***p<0.001, ****p<0.0001.

Pentamer^+^ NK cells were detected in both blood and liver of VC and HBV groups based on previous antigen exposure. (Fig. 4C). While A2:01_HBsAg_⁺ NK cells were present in both VC and HBV groups (Fig. 4C), A2:01_HBcAg_⁺ and A2:01_HBpolAg_⁺ NK cells were only present in the HBV-pbNK and HBV-hNK groups, consistent with antigen exposure in chronic infection. In addition, a significant enrichment of pentamer^+^ NK cells was measured in liver as compared to peripheral blood samples across all three pentamers (Fig. 4C).

Phenotypic analysis of single positive NK cells for all other markers showed that, compared to the VC group, HBV donors had moderate increased frequencies of TRAIL⁺ (p>0.05), FcεRIγ⁺ (p<0.05) and KIR2DL4⁺ (p>0.05) NK cells in the hepatic environment (Fig. 4D), whereas DNAM-1 and NKG2C expression was marginally elevated in HBV-pbNK samples compared to the VC-pbNK group (Fig. 4D).

MDS plot of all four sample groups demonstrated that VC-pbNK and HBV-pbNK clustered together with minimal separation, whereas VC-hNK and HBV-hNK clustered distinctively into two groups (Fig. 4E). To further resolve NK cell phenotypes, unbiased clustering and UMAP were performed, identifying 24 NK cell subclusters (Fig. 4F). UMAP visualisation showed that pbNK and hNK occupied partially overlapping regions in the UMAP, with noticeable separation by disease status (Fig. 4G). Mapping of HBV pentamer-positive populations demonstrated localisation of multiple A2:01_HBsAg_⁺, A2:01_HBcAg_⁺, and A2:01_HBpolAg_⁺ NK cells clusters within discrete regions of the NK cell landscape (Fig. 4H). Feature plots denoting expression of individual markers across the UMAP further defined major NK cell phenotypic states (Fig. 4H). hNK cells were predominantly CD56^bright^ and CD16^dim^, with an hNK-specific supercluster (composed of clusters NK0.2, NK5.1, NK5.2 and NK5.3) expressing high CD49a, FcεRIγ, TIGIT and NKG2D, whilst lacking CD62L expression. Notably, pentamer^+^ NK cells were distributed across multiple regions of the UMAP rather than localising to a single discrete cluster. These regions were characterised by diverse functional and phenotypic features (Fig. 4I) and exhibited very limited overlap with traditional HCMV-associated mNK markers such as NKG2C and FcεRIγ.

### High-dimensional phenotyping reveals compartmental and antigen-specific heterogeneity of HBV-reactive NK cells

Comparison of the 24 NK subset abundance across groups showed that tissue compartment (peripheral blood vs liver) was the primary factor determining NK population composition (Fig. 5A). Peripheral blood NK cells were dominated by NK4, NK6.1, NK6.2, NK7, NK10.2 and NK10.3, with several less abundant subsets also showing significant enrichment (Fig. 5B). NK6.1, NK6.2 and NK10.3 were preferentially enriched in VC-pbNK, NK10.2 in HBV-pbNK, and NK7 in both groups. In contrast, liver NK cells were predominantly enriched for NK0.2, NK5.1, NK5.2 and NK5.3, with NK5.1 and NK5.3 enriched in both VC-hNK and HBV-hNK (Fig. 5C). Peripheral blood NK subsets were broadly consistent with CD56^dim^ CD16^+^ effector NK cells (Fig. 5D), while hepatic NK cell subsets were largely CD56^bright^ and showed features consistent with tissue adaptation and functional regulation. These include heightened CD49a, NKG2D, NKG2A and FcεRIγ expression, higher expression of exhaustion-associated marker TIGIT and reduced CD62L (Fig.5D).

**Fig. 5.**
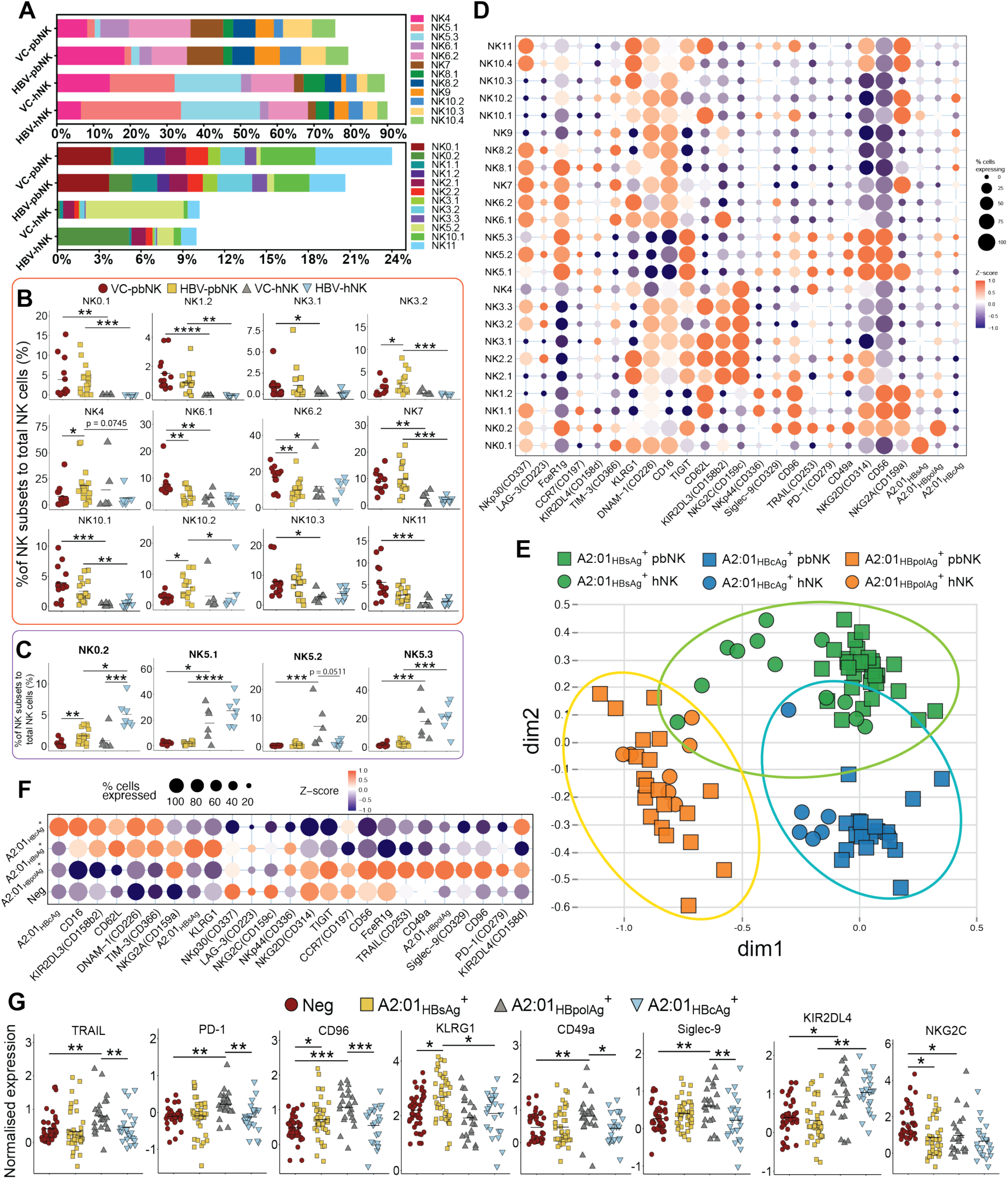
High-dimensional phenotyping of peripheral and hepatic HBV-reactive NK cell populations. (A) Relative abundance of the 24 NK cell subsets across vaccinated control peripheral blood NK cells (VC-pbNK), HBV peripheral blood NK cells (HBV-pbNK), vaccinated control hepatic NK cells (VC-hNK), and HBV hepatic NK cells (HBV-hNK). (B) Frequencies of selected peripheral blood-enriched NK cell subsets across the four cohorts. (C) Frequencies of liver-enriched NK cell subsets across the four cohorts. (D) Bubble plot showing expression of phenotypic markers and HBV pentamer binding across the 24 NK cell subsets. (E) Multidimensional scaling analysis of A2:01_HBsAg_⁺, A2:01_HBcAg_⁺, and A2:01_HBpolAg_⁺ NK cells derived from peripheral blood and liver samples. (F) Bubble plot comparing marker expression among pentamer-negative, A2:01_HBsAg_⁺, A2:01_HBcAg_⁺, and A2:01_HBpolAg_⁺ NK cells. (G) Normalised expression of NK cell functional markers in pentamer-negative, A2:01_HBsAg_⁺, A2:_01HBpolAg_⁺, and A2:01_HBcAg_⁺ NK cells. Kruskal-Wallis tests were performed to measure the statistical significance of the unpaired groups. *p<0.05, **p<0.01, ***p<0.001, ****p<0.0001.

Beyond tissue-associated redistribution, several subsets differed according to HBV infection status. The A2:01_HBpolAg_ pentamer-enriched population NK0.2 was the sole subset increased following HBV infection in both peripheral blood and liver. As A2:01_HBcAg_ pentamer binding was not restricted to a single subset, HBV-associated enrichment was difficult to ascertain. Nevertheless, the A2:01_HBcAg_ pentamer-enriched population NK10.2, in addition to NK4 and NK3.2 were enriched in HBV-infected donor blood compared with VCs, whereas NK6.1 and NK6.2 were reduced (Fig. 5A&B).

NK0.1 and NK0.2 subsets displayed distinct antigen-associated features. NK0.1 represented a CD56^dim^ effector-like phenotype with strong A2:01_HBsAg_ pentamer binding, high CD16, DNAM-1, NKp30 and KLRG1 expression, and low expression of tissue-retention (CD49a) and inhibitory signal markers (NKG2A, PD-1, TIGIT and LAG-3). NK0.2 showed the strongest binding for A2:01_HBpolAg_ pentamer and displayed a CD56^bright^ CD16^dim^ phenotype with high NKp30, FcεRIγ, TIGIT, CD96, CD49a, NKG2D and NKG2A expression, and varying expression of KIR2DL4, TRAIL, PD-1 and Siglec-9.

We next examined NK cells as defined solely by their pentamer binding, independent of the prior clustering analyses. MDS plot showed that A2:01_HBsAg_^+^, A2:01_HBcAg_^+^ and A2:01_HBpolAg_^+^ NK cells separated primarily according to pentamer specificity rather than tissue origin (Fig. 5E), supporting integrated analysis of pentamer-positive cells across blood and liver. Marker expression profiling showed that A2:01_HBpolAg_^+^ NK cells had the most distinct phenotype, with significantly increased TRAIL, PD-1, CD96, CD49a, Siglec-9 and KIR2DL4 expression compared with pentamer-negative, A2:01_HBsAg_^+^ and A2:01_HBcAg_^+^ NK cells (Fig. 5F&G). A2:01_HBsAg_^+^ NK cells showed increased CD96 and KLRG1, while A2:01_HBcAg_^+^ NK cells showed increased KIR2DL4 compared to pentamer^-^ cells only. Interestingly, all three pentamer-binding NK cells showed reduced NKG2C relative to pentamer-negative NK cells, suggesting distinct antigen-recognition mechanism compared to the HCMV-specific NKG2C^+^ NK cell memory ^26^.

### Single-cell RNA and surface protein profiling identify distinct functional states and antigen-specific transcriptional programs in HBV-reactive NK cells

To thoroughly characterise pentamer-binding mNK cells, scRNA-seq together with surface protein profiling using 12 BD AbSeq antibody-oligonucleotides (Ab-Oligos) was performed. Peripheral blood NK and CD8^+^ T cells from four VC and eight patients with CHB were FACS-sorted based on their pentamer binding using HLA-A*02:01 pentamers loaded with HBV peptides FLLTRILTI (HBsAg1), WLSLLVPFV (HBsAg2), GLSRYVARL (HBpolAg), FLPSDFFPSV (HBcAg). Similarly, an HLA-E*01:01 loaded with the VMAPRTLIL (UL40) peptide was also included to identify NKG2C+ mNK cells targeting HCMV. Pentamer-binding NK and CD8+ T cells were separately sorted together with their corresponding pentamer-negative populations. Following quality control, 49,838 NK cells and 9,058 T cells were retained for downstream analyses (Fig. 6A).

**Fig. 6.**
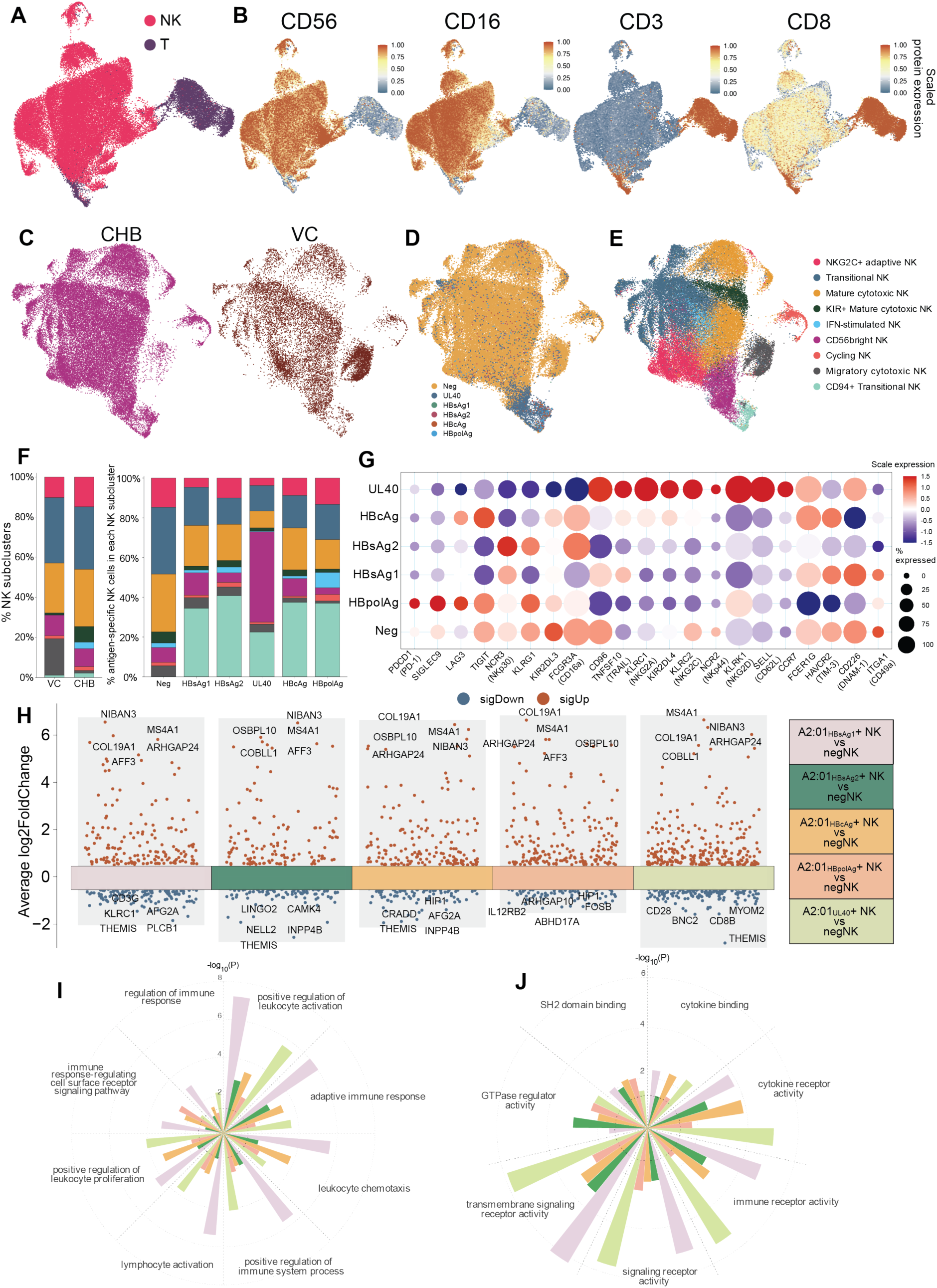
Single-cell transcriptomic and surface protein profiling reveals phenotypic and antigen-specific heterogeneity of NK cells. (A) UMAP of 49,838 NK and 9,058 CD8^+^ T cells from four vaccinated controls (VC) and eight CHB donors. (B) AbSeq surface protein expression of CD56, CD16, CD3 and CD8 confirming NK and T cell identities. (C) UMAPs of re-clustered NK cells split by CHB and VC donors. (D) NK cells were binned into nine functional populations based on transcriptional and phenotypic profiles. (E) Relative distribution of functional NK populations between VC and CHB donors (left) and across the five pentamer-specific NK populations (right). (F) Expression of 21 NK cell functional markers across HBsAg1-, HBsAg2-, HBcAg-, HBpolAg-, UL40-specific and pentamer-negative NK cells. (G) Volcano plot showing the top 5 significantly differentially expressed genes between each pentamer-binding NK cell population and the pentamer-negative NK cells. (H–I) Circular bar plots showing Over-representation analysis of differentially expressed genes in antigen-specific NK cells, showing enriched Gene Ontology Biological Process (GOBP; H) and Molecular Function (GOMF; I) terms across antigen-specific NK cell populations. The dashed line in the centre of the circular bar plots represents p = 0.05.

To confirm lineage identity and to exclude T cell contamination of the NK cell populations, surface protein expression of CD56, CD16, CD3, and CD8 were overlaid onto the NK and T cell UMAPs (Fig. 6A&B). NK cells exhibited a predominantly CD56^+^CD16^+^CD3^−^CD8^low^ phenotype, whereas CD8^+^ T cells were all CD56^−^CD16^low^CD3^+^CD8^+^ (Fig. 6A&B). These identities were further supported by RNA expression of canonical NK and T cell signature genes and by lineage-specific module scores calculated from NK/T lineage signature genes (Fig. S3, Table S4).

NK cells were next re-clustered alone, demonstrating significant albeit incomplete overlap between VC and CHB donors (Fig. 6C), and congregation of the pentamer-binding NK cell populations (Fig. 6D). To characterise differences in NK cell populations across patients, 24 subclusters were identified (Fig. S4A) that were consolidated into nine functional populations (Fig. 6E). Gene expression used to annotate NK populations is shown in Fig. S4B&C. CHB donors showed greater representation of KIR^+^ mature cytotoxic NK cells, characterised by high expression of FCER1G, KIR2DL3, KIR2DL1, and KIR3DL1, and IFN-stimulated NK cells, characterised by IFI44L, IFI6, IFIT3, MX1, OAS3, and RSAD2 (Fig. 6F, left; Fig. S4&S5). In contrast, VC donors showed a greater proportion of a migratory cytotoxic NK cell population characterised by elevated expression of KIR3DL2, GNLY, CXCR4, MYOM2, and RPS26 (Fig. 6F, left; Fig. S4&S5). Such proportional differences between VC and CHB cohorts did not reach statistical significance (data not shown).

Examination of antigen-specific (pentamer-binding) NK cells across functional populations demonstrated a significant enrichment of all 5 populations within the CD94^+^ transitional NK population (Fig. S6), characterised by high expression of CD94, AFF3 and minor elevation of NKG2A, CCL5, TIM-3 and ARHGAP24 (Fig. S4&S5, Fig. 6F). Notably, this CD94^+^ traditional NK population is nearly absent among pentamer-negative NK cells.

We next examined the five pentamer^+^ populations (Fig. 6G) for the expression of the 21 functional markers enriched among NK cells degranulating as part of a memory response (Fig. 5F). UL40-reactive NK cells demonstrated markedly higher NKG2C expression together with increased expression of activating and functional markers including CD96, TRAIL, NKG2D, and CD62L, broadly consistent with the well-established NKG2C^+^ adaptive NK cell phenotype. HBcAg-specific NK cells showed higher expression of CD16, KIR2DL3, KIR2DL4, and TIM-3, consistent with the phenotype observed by high-dimensional flow cytometry (Fig. 6G&5F). HBpolAg-specific NK cells similarly exhibited higher PD-1, SIGLEC9, TIGIT, and NKG2D expression together with lower CD16 expression (Fig. 6G&5F). HBsAg-reactive NK cells showed elevated expression of NKp30, DNAM-1, CD16, KLRG1, and TIM-3 (Fig. 6G&5F).

To comprehensively assess transcriptional programmes associated with antigen recognition, we next performed DEG analysis comparing each of the five pentamer-binding NK and T cell populations with their corresponding pentamer-negative populations. Antigen-specific NK and T cells broadly shared transcriptional changes, with recurrent upregulation of genes including NIBAN3, ARHGAP24, COL19A1, AFF3, and COBLL1 across multiple antigen specificities (Fig. 6H; Fig. S7A). ORA of Gene Ontology Biological Process (GOBP) terms further demonstrated enrichment of immune-related processes, including leukocyte and lymphocyte activation, adaptive immune responses, leukocyte chemotaxis and proliferation, and immune receptor signalling (Fig. 6I). Among NK cell populations, HBsAg1-specific NK cells showed particularly prominent enrichment across multiple immune activation and regulatory pathways, while UL40- and HBcAg-specific NK cells also demonstrated strong enrichment of leukocyte activation and related immune processes.

Gene Ontology Molecular Function (GOMF) analysis further identified enrichment of cytokine binding and cytokine receptor activity, immune and transmembrane signalling receptor activity, GTPase regulator activity, and SH2-domain binding across antigen-specific NK and T-cell populations (Fig. 6J). These enrichments were particularly pronounced in HBsAg1- and UL40-specific NK cells. In T cells, enrichment was more heterogeneous across antigen specificities, with UL40-specific T cells displaying the most prominent enrichment across several of these molecular function pathways (Fig. S7B&C).

## Discussion

In this study, we provide complementary evidence using functional, transcriptomic, phenotypic and peptide-HLA-binding data to support the emergence of antigen-responsive mNK cell populations following exposure to HBV antigens (vaccination or chronic infection). Using liver-specific and HBV infection models as well as high-resolution profiling of pentamer-bound NK cells, we demonstrate antigen-specific NK cell recognition and cytotoxicity against HBV-associated targets and identify distinct molecular features of HBV-reactive NK cells. These findings establish a mechanistic basis for antigen-specific NK cell memory in HBV and support its potential exploitation for NK cell-based immunotherapeutic strategies toward functional cure. Together, these observations support an emerging model in which human NK cell memory is not restricted to the well-characterised NKG2C-dominated adaptive response to HCMV but may arise through multiple antigen-dependent mechanisms.

Consistent with our previous finding^24^, we observed enhanced degranulation and killing against HBsAg-presenting targets in VCs, whereas CHB-derived NK cells responded to both HBsAg and HBcAg. This distinction strongly corresponds to antigen-exposure history: vaccination exposes individuals to recombinant HBsAg, whereas natural HBV infection exposes the immune system to the entirety of HBV viral proteins. Importantly, we show for the first time, heightened functional responses against antigen-pulsed autologous B cells and HepG2-NTCP cells, in addition to moDCs as previously demonstrated by us^24^, . While the memory response was reproducible across models, NK cells demonstrated heightened responses against HepG2-NTCP cells irrespective of antigen presentation, likely due to non-self and neoplastic nature inherent to any cell line; both features contributing to NK cell targeting, enabled by distinct activation/inhibitory receptor ligand expression^36, 37^. Thus, our results support antigen-enhanced NK activity but also indicate that antigen recognition most likely operates in addition to conventional NK cell surveillance mechanisms. This is particularly important for interpreting HBV infected hepatocyte experiments: Non-memory killing of uninfected cells in HBV infected HepG2-NTCP cultures (Fig. 1D) may simply reflect an increase in stress-induced activating ligands driven by neighbouring infected hepatocytes. Alternatively, uninfected cells may internalise non-infectious HBV subviral particles, suggesting that killing may result from both innate and antigen-specific NK responses enhanced by MHC presentation of internalised HBsAg. Bystander killing is indeed a feature of ALT flares *in vivo*, particularly among HBeAg^-^ individuals where the majority of cells are uninfected ^19, 38, 39^. Autologous studies using HBV infected primary hepatocytes or liver organoids will be warranted to determine how selectively these populations recognise infected non-malignant hepatocytes ^40^.

Consistent with published findings ^24, 41^, CHB NK cells retained measurable antigen-induced degranulation and cytotoxicity but failed to demonstrate comparable antigen-enhanced proliferation. Oliviero et al. described a functional dichotomy in chronic viral hepatitis in which cytotoxic functions may be relatively preserved while other antiviral functions become impaired ^42^, while Marotel et al. subsequently demonstrated that peripheral NK cells from CHB patients acquire multiple molecular features overlapping with T cell exhaustion ^43^. In line with these works, our findings suggest that persistent antigen exposure may constrain CHB NK cell expansion while leaving immediate effector responses at least partly intact. This interpretation is also compatible with the work linking HBsAg burden to altered NK activation and function in CHB^44^, noting that the relationship between circulating HBsAg and NK phenotype appears more complex than simply uniformly suppressive^44^.

Our novel identification of peptide-HLA pentamer-binding as a way of easily identifying mNK cells not only provides a potential mechanistic link between HBV antigen exposure and antigen-selective NK cell responses but also presents a significant step forward in terms of identifying and isolating such mNKs directly *ex vivo* without requiring further culture or modification. It serves as a critical enabler towards the goal of harnessing autologous mNK cells as future therapy for viral disease or cancer. Notably, pentamer-binding NK cells (Fig. 3A&B) were considerably less frequent than functionally responsive NK cells that degranulated against the antigen-specific targets (Fig. 1A-E). This discrepancy likely reflects the detection of a single epitope-specific subset by each pentamer within a broader response to multiple viral peptides derived from the same HBV antigen.

Although NK cells lack somatically rearranged antigen receptors, both inhibitory and activating KIRs as well as NKC receptors NKG2A/C demonstrate substantial peptide selectivity ^32, 45, 46^. HCMV provides the best-characterised human example: UL40-derived peptides presented by HLA-E can differentially regulate NKG2C+ adaptive NK-cell responses ^46, 47^. Prominent NKG2C expression among UL40-binding NK cells (Fig. 6G) is consistent with this established form of antigen recognition. Classical HLAs (HLA-A/B/C) also demonstrate peptide-selective recognition: activating KIR2DS1, for example, demonstrates strong HLA-C binding affinity with high peptide specificity, supporting the possibility that the HLA-bound immunopeptidome can shape NK cell memory responses ^32^. Importantly, HBV pentamer-binding NK cells were not dominated by NKG2C expression and instead exhibited antigen-dependent combinations of KIRs, activating receptors and checkpoint molecules. This extends our previous work identifying CD56^dim^CD57^+^CD69^+^KLRG1^+^ HBV-responsive mNK cells ^24^, suggesting that this mature phenotype represents one component of a broader HBV antigen-experienced repertoire. Such heterogeneity is compatible with evidence that human adaptive NK responses can involve stable KIR-associated expansions independently of NKG2C ^48^ and that antigen-specific or clonally persistent NK-cell memory can arise through distinct epigenetic states ^23, 27, 29, 49^.

This interpretation is reinforced by bulk transcriptomic analyses of functional mNK responses: Degranulating mNK cells showed cell-cycle, interferon, IL-12 and metabolic programmes while remaining transcriptionally distinguishable from K562-induced nonspecific activation, displaying similar phenotypic changes to those of cytokine-induced memory-like NK cells ^50, 51^. Established HCMV-associated adaptive-NK signatures were largely absent, consistent with HBV-responsive mNK cells differing from the more clearly defined epigenetically remodelled HCMV-adaptive phenotype ^23, 27, 49^. Our scRNA-Seq analysis similarly distributed pentamer-binding mNK cells across multiple functional states rather than one discrete population. CHB showed greater representation of KIR^+^ mature cytotoxic and IFN-stimulated NK cells, broadly consistent with previous reports of altered NK cell differentiation, interferon responses and exhaustion-associated transcriptional programmes during chronic HBV infection ^42, 52, 53^. Together with antigen-associated DEGs and enrichment of immune activation and receptor-signalling pathways, these findings support HBV-specific NK-cell memory as a heterogeneous antigen-experienced state rather than a single NKG2C- or KLRG1-defined lineage.

Collectively, our findings support a model in which HBV exposure generates a heterogeneous repertoire of antigen-experienced NK cells whose functional behaviour depends on exposure history, peptide-HLA interactions, differentiation state and chronic infection. Thus, HBV-responsive NK cells reproduce key properties of immune memory, antigen-associated recall and proliferation while differing substantially from the NKG2C-centred HCMV adaptive NK cell memory model. Identifying the definitive receptors responsible for HBV peptide-HLA recognition and determining how chronic infection alters the persistence and function of these populations will be the critical next steps toward establishing their biological and therapeutic significance.

## Abbreviations

AbSeq, Antibody-Oligonucleotide Sequencing;
cccDNA, covalently closed circular DNA;
CHB, chronic hepatitis B;
CMV, cytomegalovirus;
Cov2Spk, severe acute respiratory syndrome coronavirus 2 spike protein;
DEGs, differentially expressed genes;
DNAM-1, DNAX accessory molecule-1;
GOBP, Gene Ontology Biological Process;
GOMF, Gene Ontology Molecular Function;
GSEA, gene set enrichment analysis;
HCMV, human cytomegalovirus;
HLA, human leukocyte antigen;
hNK, hepatic natural killer cells;
HREC, Human Research Ethics Committee;
KIR, killer cell immunoglobulin-like receptor;
MAFLD, metabolic dysfunction-associated fatty liver disease;
MDS, multidimensional scaling;
mNK, memory natural killer cell;
moDC, monocyte-derived dendritic cell;
NC, negative control;
NES, normalised enrichment score;
NK, natural killer;
NKG2A, natural killer group 2 member A;
NKG2C, natural killer group 2 member C;
NKG2D, natural killer group 2 member D;
NTCP, sodium taurocholate cotransporting polypeptide;
ORA, over-representation analysis;
PBMC, peripheral blood mononuclear cell;
pbNK, peripheral blood natural killer cells;
PD-1, programmed cell death protein 1;
qHBsAg, quantitative hepatitis B surface antigen;
SARS-CoV-2, severe acute respiratory syndrome coronavirus 2;
scRNA-seq, single-cell RNA sequencing;
SMART-seq, Switching Mechanism at 5′ End of RNA Template sequencing;
TCR, T-cell receptor;
TIGIT, T-cell immunoreceptor with immunoglobulin and immunoreceptor tyrosine-based inhibitory motif domains;
TRAIL, tumour necrosis factor-related apoptosis-inducing ligand;
UMAP, uniform manifold approximation and projection;
VC, vaccinated control.

## Supporting information

Supplementary file that contains all supplemental methods, figures and tables

CTAT table that contains all the materials, softwares and cell lines used in this study.

## Acknowledgement

We sincerely thank Sarah Bae, Keshni Sharma, Christine Gonzales and Krupa Gadala for performing the blood collection of human blood samples from both VC and CHB donors. We sincerely thank Suat Dervish for the valuable advice and guidance in designing the high-dimensional 28-colour flow cytometry panel used for phenotypic analysis of peripheral and hepatic NK cells.

## Authors contributions

Dishen Chen, Golo Ahlenstiel and Scott Read conceived and designed the study. Dishen Chen planned and performed the experiments, acquired and processed the experimental data, conducted downstream data and bioinformatic analyses, prepared the figures, interpreted the results and wrote the original manuscript. Golo Ahlenstiel and Scott A Read supervised the study, contributed to experimental design and interpretation of the results, and reviewed and edited the manuscript. Harout Ajoyan and Thomas Tu performed and supported HBV infection of HepG2-NTCP cells, provided concentrated HBV inoculum and the HepAD38 cell line. Edwin Lau performed FACS sorting for the SMART-seq experiments and assisted with the FACS sorting of the AbSeq scRNA-seq experiment. Joey Lai and David Zheng performed the SMART-seq and scRNA-seq Rhapsody workflows and sequencing library preparation. Brian Gloss performed initial sequencing data processing, including read quality control, mapping and alignment, and generation of raw count matrices. Scott Read additionally assisted with PBMC isolation, NK cell degranulation and killing assays. All authors contributed to the interpretation of the study where appropriate, reviewed the manuscript and approved the final version.

## Data and code availability statement

The sequencing data, processed data objects and codes are available upon reasonable request.

## Declaration statement for the use of generative AI technologies

During the preparation of this manuscript, the authors used ChatGPT (OpenAI) to assist with language editing. ChatGPT was also used to assist with construction, refining, and troubleshooting R code used for the downstream bioinformatic analysis and visualisation of SMART-seq and AbSeq/scRNA-seq data. All analytical approaches, code, outputs, statistical results, and biological interpretations were reviewed and verified by the authors. Generative AI was not used to generate experimental data or interpret the study findings.

