## Supplementary file that contains all supplemental methods, figures and tables for "Peptide-HLA binding identifies heterogeneous antigen-specific memory natural killer targeting hepatitis B virus"

Table of contents

Supplementary methods……………………………………….....………….…………..2

Supplementary figures………………………………………………...……………......13

Supplementary tables…………………………………………………………………...25

Supplementary references………………………………………….…………………..32

### **Supplementary methods**

**Clinical assessment of steatosis, MAFLD and liver fibrosis**

The presence of hepatic steatosis, metabolic dysfunction-associated fatty liver disease (MAFLD), and liver fibrosis was determined through an integrated clinical assessment incorporating available laboratory investigations, abdominal ultrasonography, and transient elastography (FibroScan). Laboratory parameters included routine liver biochemistry and relevant metabolic markers available from the participants’ clinical records. Abdominal ultrasonography was used to assess radiological features consistent with hepatic steatosis and other structural liver abnormalities. FibroScan was used to provide a non-invasive assessment of liver stiffness, as an indicator of hepatic fibrosis. The final diagnosis and classification of steatosis, MAFLD, and liver fibrosis were based on the integrated interpretation of biochemical and imaging findings made by the treating clinical teams from Blacktown and Westmead Hospital, as documented in the participants’ medical records.

**Generation and antigen loading of target cells**

To generate monocyte-derived dendritic cells (moDCs), CD14⁺ monocytes were isolated from PBMCs by magnetic bead separation (Miltenyi Biotec) and cultured in complete RPMI supplemented with human IL-4 (500 U/mL) and GM-CSF (50 ng/mL) for 7 days at 37°C and 5% CO₂. Half of the medium was replaced every second day with fresh medium containing full concentrations of IL-4 and GM-CSF.

Autologous B cells and moDCs were pulsed with recombinant HBsAg or HBcAg (10 μg/mL) for 16 hours. Cells receiving an equivalent volume of DPBS were used as negative controls. Following antigen loading, cells were extensively washed before coculture with NK cells. HepG2-NTCP cells were transfected with recombinant HBsAg or HBcAg using the Xfect Protein Transfection Kit (Takara Bio, USA) according to the manufacturer’s protocol. Negative control (NC) cells underwent the same procedure using ultrapure water. HepG2-NTCP cell line was kindly gifted by A/Prof Thomas Tu.

**HBV infection of HepG2-NTCP cells**

HepG2-NTCP cells were infected with genotype-D HBV (Galibert strain, NC_003977, kindly gifted by A/Prof Thomas Tu) at a multiplicity of infection of 2,000 viral particles/cell. Cells were spin-inoculated at 1,000 × g for 30 min at 37°C and maintained in infection medium containing 2.5% DMSO and 4% PEG8000. Following 24 hours of exposure to HBV inoculum, cells were washed and cultured for a further 5 days before use in NK cell functional assays.

**HepAD38 HBV replication model**

HepAD38 cells (kindly gifted by A/Prof Thomas Tu) were maintained in complete DMEM containing tetracycline (2 μg/mL; Tet-on) to suppress HBV pregenomic RNA transcription and viral replication. HBV replication was induced by tetracycline withdrawal for 5 days (Tet-off) before co-culture. Tet-on and Tet-off HepAD38 cells were subsequently used as target cells in NK cell functional assays.

**NK cell degranulation, target cell killing and proliferation assays**

Purified NK cells were cultured overnight in complete RPMI before functional assays. B cells, moDCs, HepG2-NTCP, HepAD38 and K562 target cells were labelled with CellTrace Violet (CTV) before co-culture. NK cells were co-cultured with target cells at an effector-to-target (E:T) ratio of 5:1 for 6 hours. Anti-CD107a antibody was added at the beginning of co-culture to assess NK cell degranulation. Target cell killing was determined by flow cytometry based on identification of CTV-labelled target cells and viability staining.

For HBV infection experiments, infection-naïve HepG2-NTCP cells were mixed with cells from HBV-infected cultures at a 1:1 ratio before NK cell co-culture, enabling simultaneous identification of infection-naïve, HBV-exposed uninfected and HBV infected target populations by flow cytometry.

For proliferation assays, NK cells were labelled with CTV and cocultured with antigen-presenting B cells, moDCs or HepG2-NTCP cells for 10 days. Cultures were supplemented with IL-15 (10 ng/mL) and IL-2 (100 U/mL). Media change was performed every other day by replacing half of the media with fresh media with a full dose of IL-15 and IL-2. NK cell proliferation was determined by CTV dilution using flow cytometry.

**HLA-A*02:01 pentamer staining**

PBMCs from HLA-A*02^+^ HC and HBV-infected donors were stained with HLA-A*02:01 pentamers containing HBV-derived peptides, including HBsAg (FLLTILTI)-, HBcAg (FLPSDFFPSV)- and HBpolAg (GLSRYVARL)-derived epitopes, together with an HLA-A*02:01 negative-control pentamer. NK cells were defined as live CD3⁻CD56⁺ lymphocytes and T cells as CD3⁺CD56⁻ lymphocytes.

For confirmatory experiments, an expanded flow cytometry panel incorporating TCRαβ and TCRγδ was used to exclude conventional and γδ T cells from the NK cell population. A SARS-CoV-2 spike (Cov2Spk, YLQPRTFLL)-derived HLA-A*02:01 pentamer and an HLA-E:01-UL40 (VMAPRTLIL) pentamer were additionally included to assess antigen-binding NK cell populations against non-HBV viral antigens.

**SMART-seq transcriptomic profiling**

NK cells from three HBV- and SARS-CoV-2-vaccinated healthy donors were co-cultured with moDCs or HepG2-NTCP cells presenting HBsAg, Cov2Spk or a no-antigen negative control (NC). K562 cells were included as an antigen-nonspecific NK cell activation control. Following co-culture, degranulating CD107a⁺ and non-degranulating CD107a⁻ NK cells were FACS-sorted, generating 42 populations for SMART-seq analysis.

Sequencing libraries were generated from sorted populations and sequenced using an Illumina platform. Following preprocessing and generation of gene-count matrices, differential expression analyses were performed across predefined pairwise contrasts. Multidimensional scaling, hierarchical clustering and correlation analyses were used to assess transcriptional similarity across antigen, target-cell and activation conditions.

Gene-set enrichment analysis was performed using ClusterProfiler. Pathway significance was assessed using permutation-based enrichment testing, with p-values adjusted for multiple testing using the Benjamini-Hochberg false-discovery rate approach.

**High-dimensional spectral flow cytometry analysis**

Flow cytometry data were analysed using conventional gating followed by high-dimensional analysis in R. A 28-colour spectral flow cytometry panel was developed incorporating candidate markers identified from SMART-seq together with established NK cell activation, inhibitory, tissue-residency, exhaustion and memory-associated markers. These included NKp30, NKp44, NKG2A, NKG2C, NKG2D, KIR2DL4, DNAM-1, CD16, CD49a, CD62L, FcεRIγ, KLRG1, TRAIL, TIGIT, LAG-3, PD-1, CD96 and Siglec-9. HLA-A*02:01 HBsAg, HBcAg and HBpolAg pentamers were incorporated into the panel to identify antigen-binding NK cells in peripheral blood and liver.

Live CD45⁺CD3⁻CD56⁺ NK cells were identified and exported for downstream analysis. Dimensionality reduction and unbiased clustering identified 24 phenotypic NK cell subsets. Multidimensional scaling and UMAP were used to assess phenotypic similarities according to tissue compartment, HBV infection status and pentamer specificity. Cluster abundance was compared between HC peripheral blood, HBV peripheral blood, HC liver and HBV liver NK cell populations. Marker expression was additionally compared between pentamer-negative, A2:01HBsAg⁺, A2:01HBcAg⁺ and A2:01HBpolAg⁺ NK cells. Further details of high-dimensional flow cytometry analysis are provided in the supplementary material.

**Clinical and virological association analyses**

Diagnosis of steatosis, MAFLD, and fibrosis was established through integrated assessment of blood tests, abdominal ultrasound, and FibroScan results. Clinical and laboratory data included quantitative HBsAg, HBV DNA, HBeAg status and FibroScan liver stiffness. Pentamer-binding NK and T cell frequencies were assessed against continuous clinical variables using correlation analyses and were additionally compared following clinically relevant categorical stratification.

Quantitative HBsAg was stratified as HBsAg loss, low (<250,000 pg/ml), intermediate (250,000–<2,500,000 pg/ml) and high (≥2,500,000 pg/ml). HBV DNA was classified as undetectable, low-level detectable (<2,000 IU/ml) or elevated (≥2,000 IU/ml).

**Isolation and sorting of antigen-specific NK and T cells for downstream scRNA-Seq and AbSeq analysis**

Peripheral blood NK and CD8⁺ T cells from four VC and eight patients with chronic CHB were analysed using single-cell RNA sequencing (scRNA-seq) combined with BD AbSeq surface-protein profiling via the BD Rhapsody platform. NK cells and T cells were first isolated using magnetic bead isolation. Isolated NK and T cells were then stained with fluorophore-conjugated antibodies for CD56, CD3 and CD8, AbSeq-oligo antibodies, BD AbSeq sample multiplexing antibodies, peptide-HLA pentamers, DAPI for live/dead and FACS-sorted using the BD FACSDiscover S8 Cell Sorter. HLA-A*02:01 pentamers loaded with HBV-derived peptides FLLTRILTI (HBsAg1), WLSLLVPFV (HBsAg2), FLPSDFFPSV (HBcAg) and GLSRYVARL (HBpolAg) were used to identify HBV antigen-binding populations. An HLA-E*01:01 pentamer loaded with VMAPRTLIL (UL40) was included to identify HCMV-associated antigen-specific populations. Pentamer-positive NK and CD8⁺ T cells were sorted together with their corresponding pentamer-negative populations for downstream single-cell analysis. All procedures involved in the Rhapsody workflow and the downstream sample preparation as well as library preparation were performed by Dr Joey Lai and Dr David Zheng from the Genomic facility at the Westmead Research Hub (WRH). Sequencing was performed using the Illumina NovaSeq X platform by the Australian Genome Research Facility.

**Alignment, quality control and data preprocessing**

Raw sequencing reads generated from AbSeq scRNA-Seq libraries on the Illumina platform were processed with read quality assessment, adapter and quality trimming, alignment to the human reference genome (GRCh38), post-alignment quality control, and generation of a gene count matrix for downstream analyses. The above-mentioned sequencing reads preprocessing was performed by Dr Brian Gloss from the WRH Bioinformatics Facility. All downstream analysis and raw counts data quality controls were performed using the R language in RStudio. Low-quality cells were excluded prior to downstream analysis, and putative doublets were identified using scDblFinder and removed. Experimental metadata were assigned to individual cells according to donor, clinical group and antigen specificity.

Preprocessed data were normalised and transformed using the SCTransform workflow in Seurat. Principal component analysis (PCA) was subsequently performed for dimensionality reduction, followed by construction of a shared nearest-neighbour graph, unsupervised clustering and Uniform Manifold Approximation and Projection (UMAP) for two-dimensional visualisation.

**NK and T cell lineage identification**

NK and T cell identities were assessed using both transcriptomic and AbSeq protein-expression data. AbSeq expression of CD56, CD16, CD3 and CD8 was used to confirm the identities of the major cell populations. NK cells predominantly exhibited a CD56⁺CD16⁺CD3⁻ phenotype, whereas CD8⁺ T cells exhibited a CD3⁺CD8⁺ phenotype. Lineage identity was additionally evaluated using RNA-based module scores generated from predefined NK and T cell gene signatures (Table S4). These transcriptomic signatures were used together with AbSeq surface-protein expression to exclude residual lineage contamination and confirm cell identities.

**NK cell re-clustering and functional annotation**

Following lineage identification, NK cells were seperated from the combined dataset and independently re-clustered. Unsupervised clustering resolved 24 NK cell subclusters, which were subsequently consolidated into nine functional NK cell populations according to their transcriptional profiles, AbSeq protein expression and established NK cell functional markers. Additionally, cluster-specific marker genes were identified using the “FindAllMarkers” function from Seurat R package, to further assist with the annotation of the nine functional NK cell populations. The relative representation of these functional populations was examined between VC and CHB donors and across the five pentamer-binding NK cell populations. Antigen-specific populations were defined according to HBsAg1, HBsAg2, HBcAg, HBpolAg or UL40 pentamer binding and compared with pentamer-negative NK cells. The distribution of antigen-specific NK cells across functional populations was calculated at the donor level. Enrichment of CD94⁺ transitional NK cells among individual pentamer-positive populations relative to the corresponding pentamer-negative population was assessed using paired Wilcoxon signed-rank tests.

**NK and T cell Pseudobulk differential gene expression analysis**

DEG analysis of the scRNA-seq data was performed using a donor-level pseudobulk approach with edgeR and limma packages in R. Analyses were performed separately for NK and T cells according to peptide-HLA pentamer specificity. Raw RNA counts from the Seurat RNA assay were used for pseudobulk analysis. A predefined panel of B cell-associated genes, including B cell lineage/B-cell receptor genes and immunoglobulin genes (CD79A, CD79B, BANK1, PAX5, FCRL1, FCRL2, FCRL4, FCRL5, CD22, BLK, BCL11A, EBF1, CD19, IGKC, IGLC1, IGLC2, IGLC3, IGLC6, IGLC7, IGHM, IGHD, IGHG1, IGHG2, IGHG3, IGHG4, IGHA1, and IGHA2.), was excluded to minimise residual B cell-derived transcriptional contamination. HBpolAg and HBcAg-pentamer^+^ NK and T cells from VC donors were removed for the downstream DEG analysis. Raw gene counts were subsequently summed across all eligible cells belonging to the same donor, clinical group and NK/T antigen-specificity group, generating one pseudobulk expression profile for each donor–condition combination using sparse-matrix operations implemented in the Matrix package. Thus, individual donors, rather than individual cells, represented the biological replicates for differential expression testing. TMM-normalised pseudobulk counts were transformed using the “voomWithQualityWeights” function from the limma package. Differential expression was then assessed using linear models fitted with the function “lmFit” from limma, with donor identity incorporated as a blocking factor in the design matrix. This approach controlled for inter-donor transcriptional variability while testing the within-donor effect of pentamer-binding status. Empirical Bayes moderation was performed using the “eBayes” function from limma. For all analyses, gene-level statistics were extracted using limma “topTable” function. Multiple-testing correction was performed using the Benjamini-Hochberg procedure implemented by limma, with the resulting adjusted P value representing the false discovery rate (FDR)-adjusted P value. Genes were classified as significantly upregulated when FDR <0.05 and log₂ fold change ≥0.5, and significantly downregulated when FDR <0.05 and log₂ fold change ≤−0.5.

**Gene Ontology (GO) over-representation analysis**

Over-representation analysis (ORA) was performed using the clusterProfiler package to identify biological pathways enriched among DEGs in pentamer-binding NK and T cells compared with their corresponding pentamer-negative populations. GO ORA was performed using the “enrichGO” function, separately for Biological Process (BP) and Molecular Function (MF) ontologies. Enrichment was assessed using a nominal p<0.05 threshold. Enriched terms were visualised according to statistical significance across the five antigen-specific populations and were visualised using circularised bar plots.

**Statistical analysis**

Statistical analyses were performed using GraphPad Prism and R. Comparisons between two independent groups were performed using the Mann-Whitney U test where data were non-normally distributed. Comparisons involving three or more independent groups were performed using the Kruskal-Wallis test or two-way ANOVA. Paired analyses were performed using the paired Wilcoxon signed-rank test or Friedman test, as appropriate. Associations between continuous variables were assessed using correlation and linear regression analyses, with coefficients of determination (R²) and p-values reported where applicable. Multiple-testing correction for transcriptomic and pathway analyses was performed using the Benjamini-Hochberg procedure. Statistical significance was defined as *p<0.05, **p<0.01, ***p<0.001 or ****p<0.0001

### **Supplementary figures**

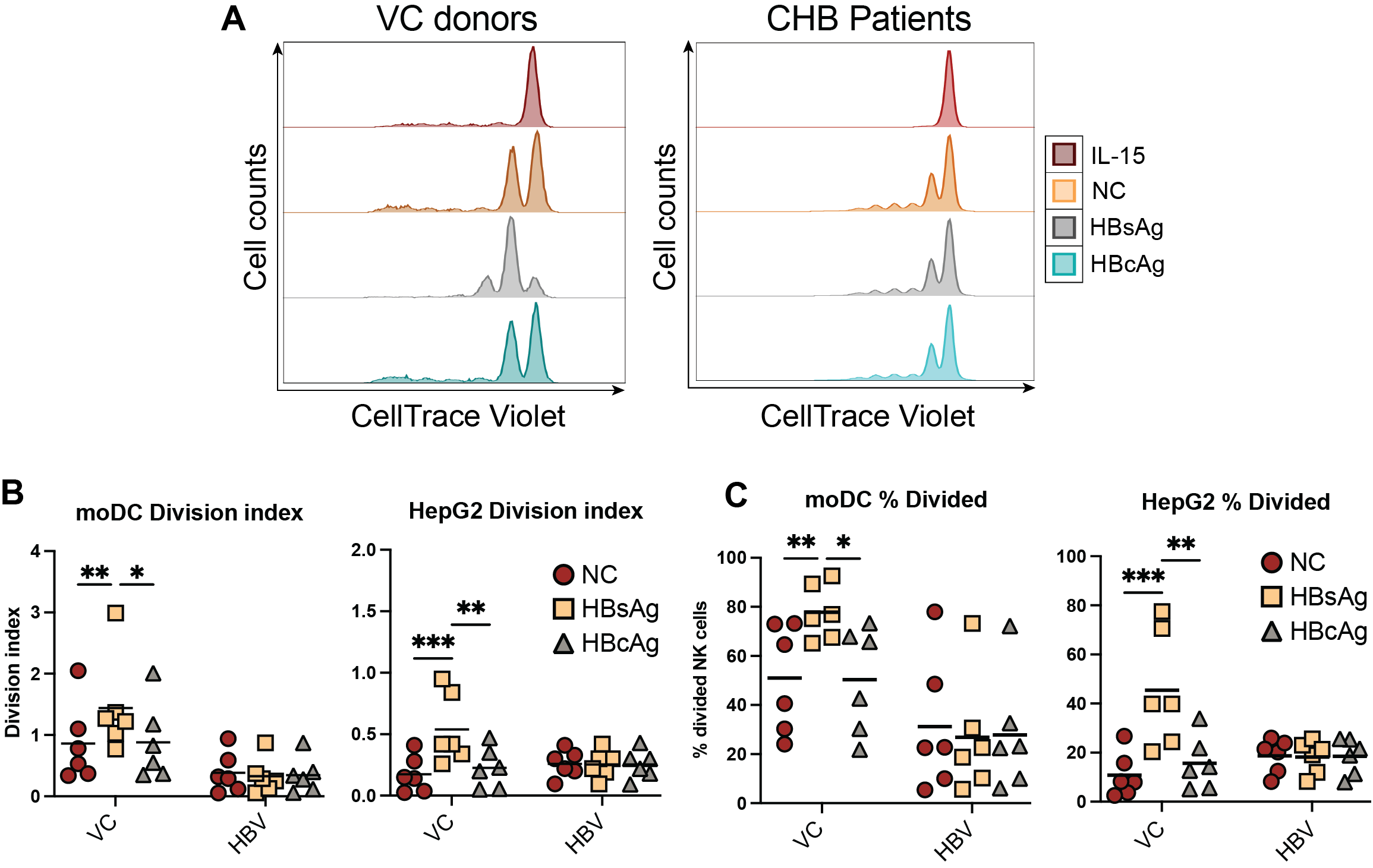

**Fig. S1 HBV antigen-induced NK cell proliferative responses from vaccinated healthy controls and patients with chronic HBV infection.** (A) Representative CellTrace Violet proliferation profiles of NK cells from vaccinated healthy control (VC) donors and patients with chronic HBV infection (CHB) following culture with a low dose of IL-15 alone or co-culture with antigen-presenting target cells (monocyte-derived dendritic cells: moDC or HepG2-NTCP cells) under no-antigen control (NC), HBsAg, or HBcAg conditions supplemented with IL-15 and IL-2. Progressive dilution of CellTrace Violet indicates successive NK cell divisions. (B) Division index of NK cells from VC and CHB donors following co-culture with HBV antigen-presenting monocyte-derived dendritic cells (moDCs) or HepG2-NTCP cells under NC, HBsAg, and HBcAg conditions. (C) Percentage of divided NK cells from VC and CHB donors following co-culture with moDC or HepG2-NTCP targets under NC, HBsAg, and HBcAg conditions. Each symbol represents an individual donor. The middle line represents the mean. Statistical comparisons between conditions were performed using the Friedman test. *p < 0.05, **p < 0.01, ***p < 0.001. CHB, chronic hepatitis B; HBcAg, hepatitis B core antigen; HBsAg, hepatitis B surface antigen; moDC, monocyte-derived dendritic cell; NC, no-antigen control; NK, natural killer; VC, vaccinated control.

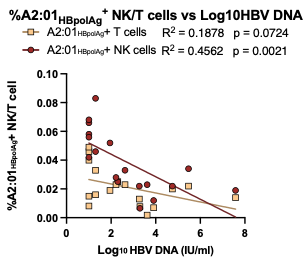

**Fig. S2 Associations between HBV peptide–HLA pentamer-binding NK and T cells and HBV DNA level.** Linear regression correlation between A2:01HBpolAg-binding NK/T cell frequencies and log10 serum HBV DNA concentration (IU/ml). Only patients with quantifiable HBV DNA serum level and matching pentamer staining result were included in the analysis. n = 18.

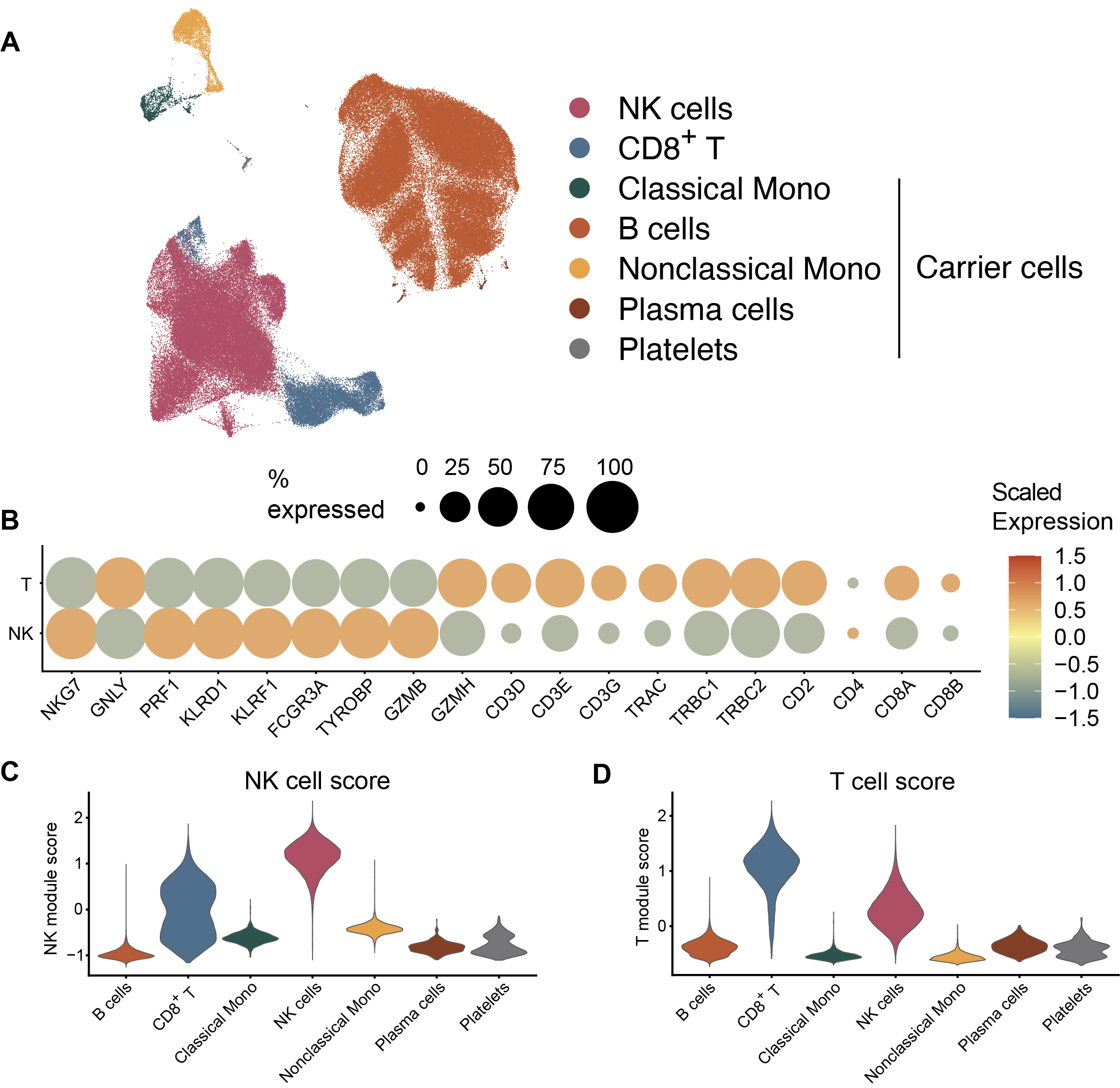

**Fig. S3 Transcriptomic validation of NK and T cell lineage identity by canonical marker expression and lineage-specific module scores.** (A) UMAP visualisation of the single-cell RNA-sequencing dataset showing the transcriptional distribution of the major cell populations identified. Cells are coloured according to their assigned cell identity, demonstrating separation of NK and T cell populations and the distribution of carrier cell populations retained in the dataset. (B) Dot plot showing RNA expression of canonical NK and T cell lineage-associated genes across the identified NK and T cell populations. (C&D) Violin plots showing the distribution of NK and T cell lineage-specific module scores across the indicated cell populations. NK and T cell module scores were calculated from the corresponding gene sets shown in Table S4.

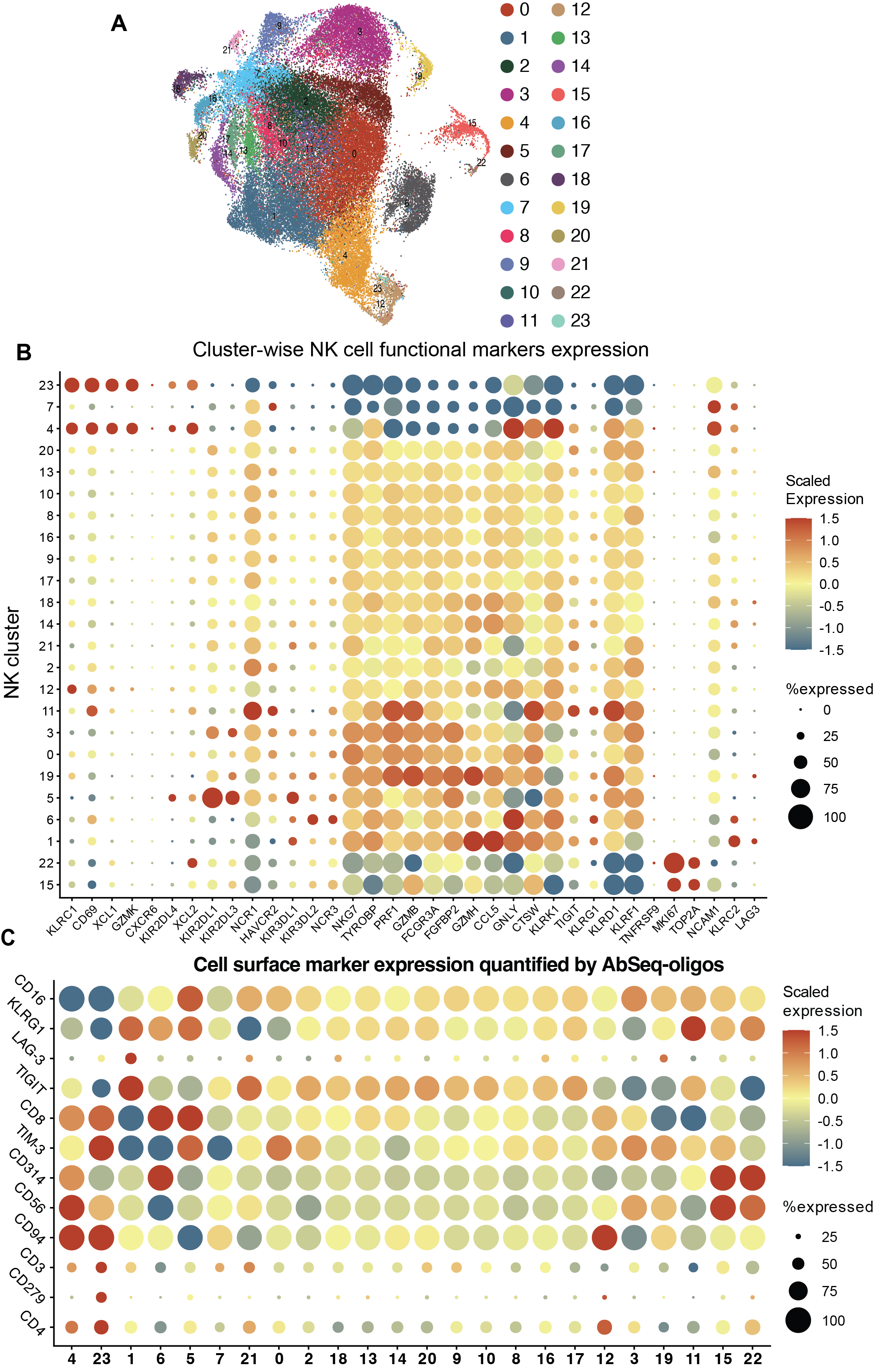

**Fig. S4 Transcriptomic and surface protein characterisation of NK cell clusters identified by single-cell RNA sequencing and AbSeq analysis.** (A) UMAP visualisation of the 24 NK cell clusters following selection of NK cells from the complete single-cell dataset and subsequent re-clustering. (B) Dot plot showing RNA expression of selected NK cell functional and phenotypic markers across the 24 NK cell clusters. Clusters are arranged according to similarities in their marker-expression profiles to facilitate functional annotation and subsequent consolidation into broader NK cell functional populations. (C) Dot plot showing surface protein expression quantified using 12 AbSeq antibody-oligonucleotide conjugates across the 24 NK cell clusters. Expression of CD16, KLRG1, LAG-3, TIGIT, CD8, TIM-3, CD314 (NKG2D), CD56, CD94, CD3, CD279 (PD-1), and CD4 was assessed. Clusters are arranged according to similarities in their marker-expression profiles. All panels represent analyses restricted to only the NK cell population.

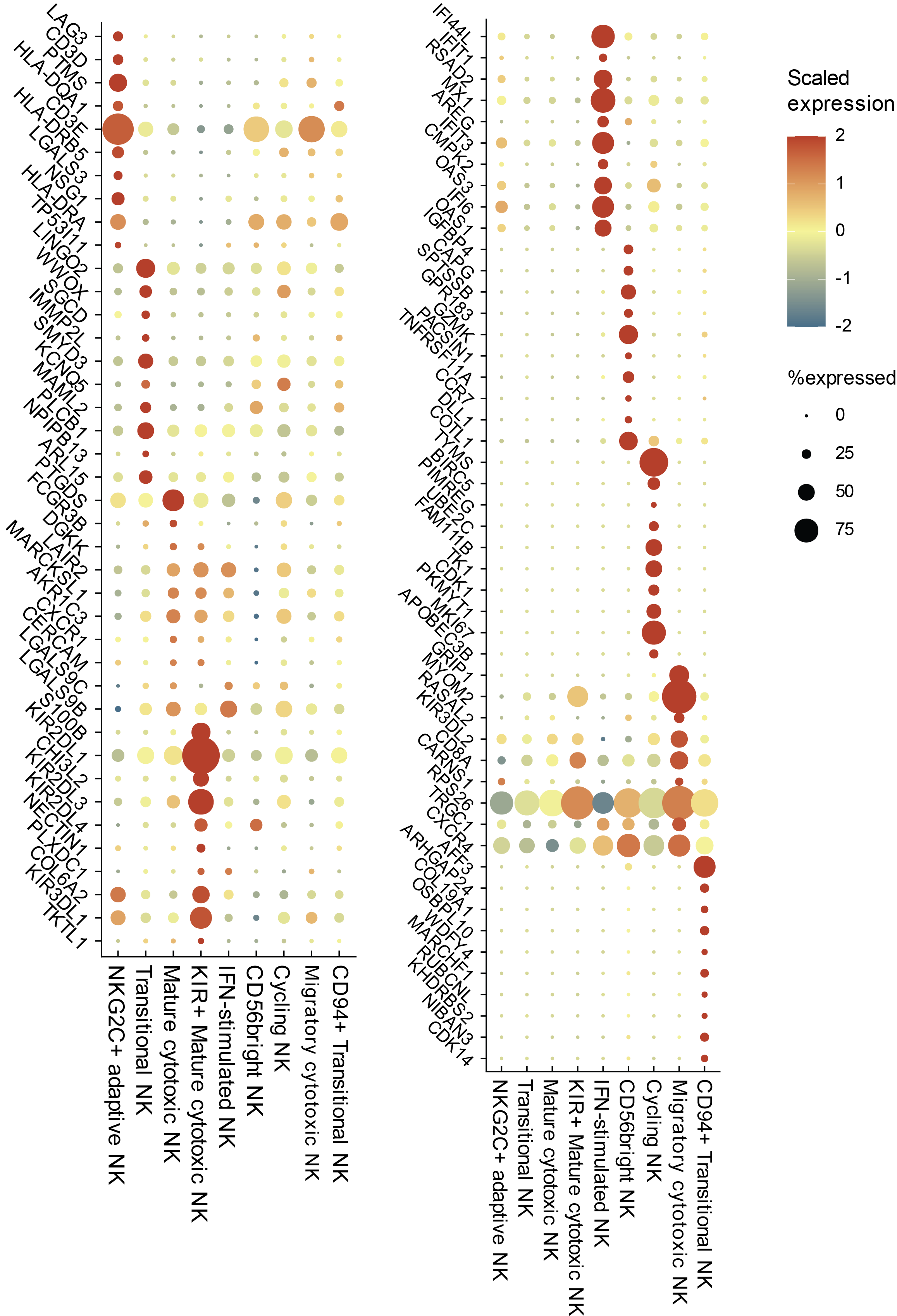

**Fig. S5 Differential marker gene expression profiles across the consolidated NK cell functional populations.** Dot plots showing the scaled normalised RNA expression level of top marker genes identified across the nine consolidated NK cell functional populations following transcriptional re-clustering and functional annotation of the NK cell compartment. Genes shown represent characteristic markers contributing to the transcriptional variances of each functional NK cell population, including NKG2C⁺ adaptive NK, transitional NK, mature cytotoxic NK, KIR⁺ mature cytotoxic NK, IFN-stimulated NK, CD56bright NK, CD94⁺ transitional NK, cycling NK, and migratory cytotoxic NK cells.

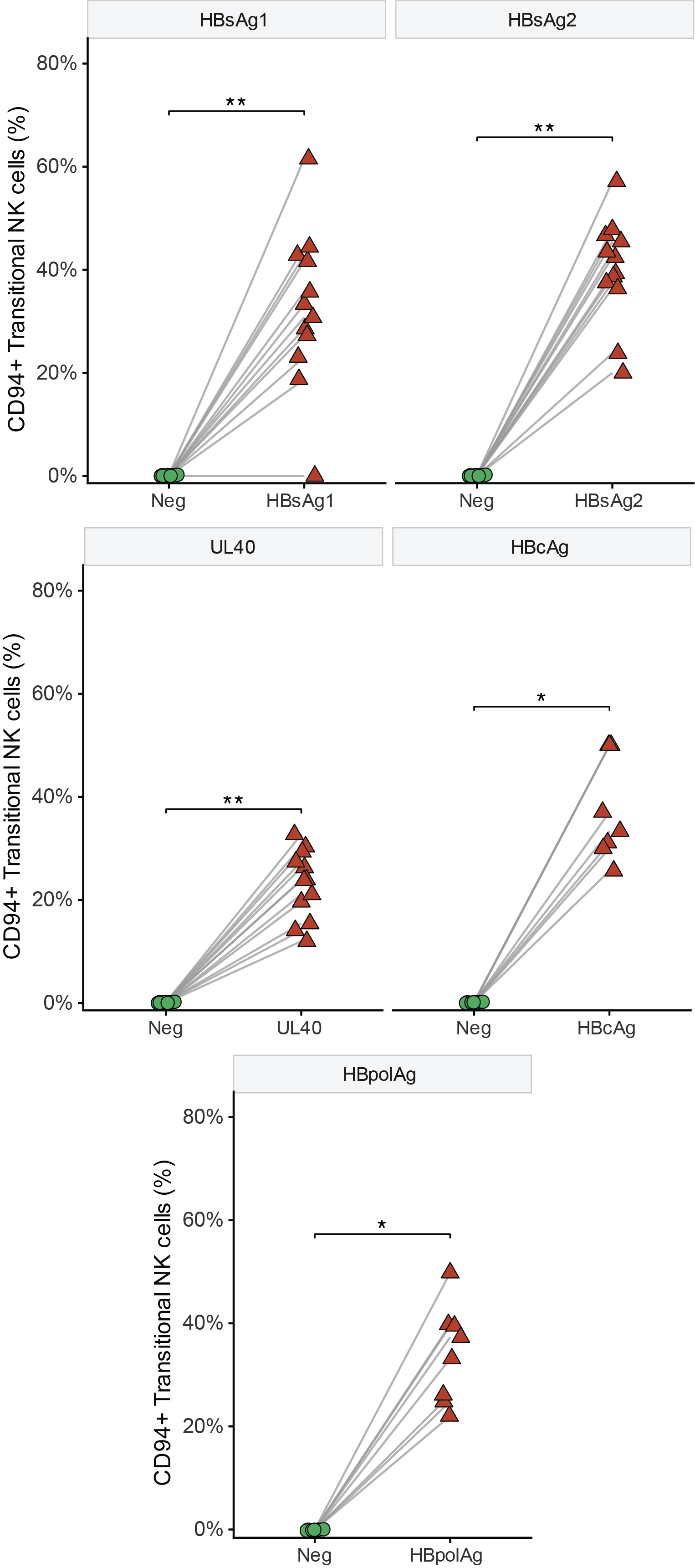

**Fig. S6 Enrichment of peptide-HLA pentamer-binding within CD94⁺ the transitional NK cell population.** Proportions of CD94⁺ transitional NK cells within each of the five pentamer-positive NK cell populations were compared with their corresponding pentamer-negative NK cell populations at the individual donor level. Each symbol represents the percentage of CD94⁺ transitional NK cells within the indicated pentamer-positive or pentamer-negative NK cell population from an individual donor. Grey lines connect matched pentamer-positive and pentamer-negative populations from the same donor. Statistical significance was assessed using paired Wilcoxon signed-rank tests. *p<0.05, **p<0.01.

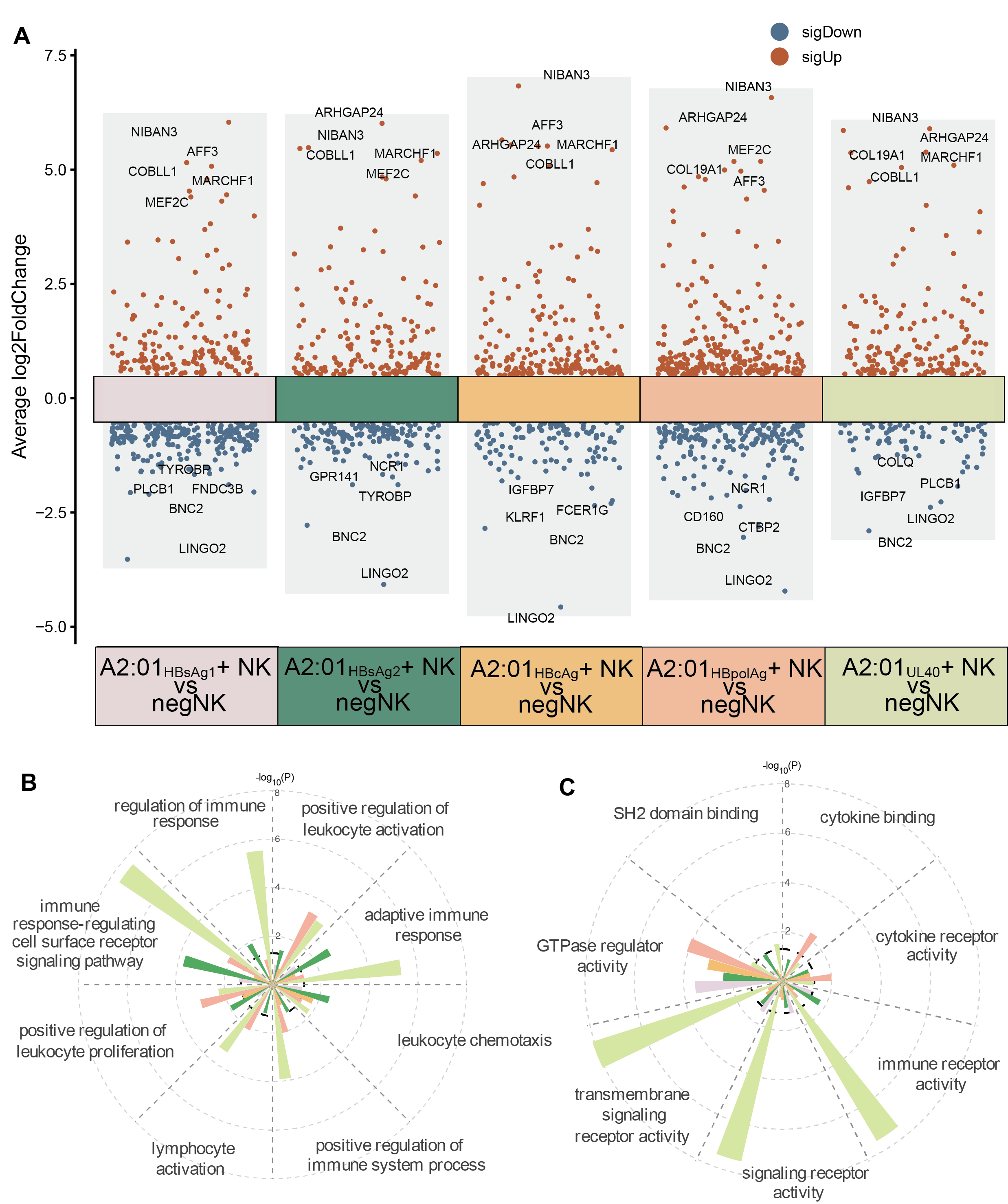

**Fig. S7 Differential gene expression and pathway analysis of peptide-HLA pentamer-binding T cell populations.** (A) Volcano plots showing differentially expressed genes (DEGs) between each pentamer-binding T cell population and the corresponding pentamer-negative T cell population. The top five significantly upregulated and downregulated DEGs for each comparison are labelled. (B&C) Circular barplots showing over-representation analysis of DEGs identified in the five antigen-specific T cell populations. Enrichment of the Gene Ontology (B) Biological Process (GOBP) and (C) Molecular Function (GOMF) terms are shown across the five pentamer-binding T cell populations. Bar length represents the −log10(P value) of enrichment, with colours corresponding to the respective pentamer specificity. The dashed circular line represents the significance threshold of p = 0.05.

### **Supplementary tables**

**Table S1. SMART-Seq experimental pairwise comparisons and associated differentially expressed genes.**

| **Comparison** | **Comparison** | **up** | **down** |
| --- | --- | --- | --- |
| **CD107a^+^ vs CD107a^−^ NK cells** | moDC-HBsAg+ VS moDC-HBsAg- | 87 | 42 |
|  | moDC-Cov2Spk+ VS moDC-Cov2Spk- | 69 | 22 |
|  | moDC-NC+ VS moDC-NC- | 1056 | 654 |
|  | Hep-HBsAg+ VS Hep-HBsAg- | 398 | 181 |
|  | Hep-Cov2Spk+ VS Hep-Cov2Spk- | 227 | 132 |
|  | Hep-NC+ VS Hep-NC- | 656 | 500 |
|  | K562-NC+ VS K562-NC- | 378 | 118 |
| **HBV surface antigen vs SARS-CoV-2 spike antigen** | moDC-Cov2Spk+ VS moDC-HBsAg+ | 0 | 0 |
|  | Hep-Cov2Spk+ VS Hep-HBsAg+ | 0 | 1 |
| **Antigen vs no antigen** | moDC-HBsAg+ VS moDC-NC+ | 750 | 870 |
|  | moDC-Cov2Spk+ VS moDC-NC+ | 690 | 734 |
|  | Hep-HBsAg+ VS Hep-NC+ | 1332 | 1578 |
|  | Hep-Cov2Spk+ VS Hep-NC+ | 1363 | 1600 |
| **Antigen vs K562** | moDC-HBsAg+ VS K562-NC+ | 80 | 29 |
|  | moDC-Cov2Spk+ VS K562-NC+ | 85 | 23 |
|  | Hep-HBsAg+ VS K562-NC+ | 121 | 48 |
|  | Hep-Cov2Spk+ VS K562-NC+ | 116 | 62 |
| **moDC vs HepG2-NTCP** | Hep-HBsAg+ VS moDC-HBsAg+ | 1 | 3 |
|  | Hep-Cov2Spk+ VS moDC-Cov2Spk+ | 5 | 5 |

Cov2Spk, severe acute respiratory syndrome coronavirus 2 (SARS-CoV-2) spike antigen; HBsAg, hepatitis B surface antigen; HBV, hepatitis B virus; Hep, HepG2-NTCP cells; K562, human chronic myelogenous leukaemia cell line K562; moDC, monocyte-derived dendritic cell; NC, no-antigen negative control; NK, natural killer.

+ and − indicate CD107a-positive and CD107a-negative NK cell populations, respectively;

up and down indicate the numbers of significantly upregulated and downregulated differentially expressed genes, respectively.

**Table S2. List of markers for adaptive NK cells associated with various viral infections.**

| Virus | Markers | Selection | Species | Reference |
| --- | --- | --- | --- | --- |
| CMV | Ly49H | Positive | Mice | ^1^ |
|  | KLRG1 | Positive | Mice | ^1^ |
|  | CD27 | Negative | Mice | ^1^ |
|  | NKG2C | Positive | Human | ^2^ |
|  | CD2 | Positive | Human | ^3^ |
|  | FcεRIγ | Negative | Human | ^4^ |
|  | NKG2A | Negative | Human | ^5^ |
|  | CD94 | Positive | Human | ^2^ |
|  | CD57 | Positive | Human | ^6^ |
| HBV | FcεRIγ | Negative | Human | ^7^ |
|  | CD56^*^ | Negative | Human | ^7^ |
|  | CD57 | Positive | Human | ^7^ |
|  | Helios | Negative | Human | ^7^ |
|  | NKG2D | Positive | Human | ^8^ |
|  | CD69 | Positive | Human | ^8^ |
|  | KLRG1 | Positive | Human | ^8^ |
|  | CD49a | Positive | Human | ^9^ |
|  | CD16 | Negative | Human | ^9^ |
| EBV | NKG2A | Positive | Human | ^10^ |
|  | CD56^*^ | Negative | Human | ^10^ |
|  | CD57 | Positive | Human | ^10^ |
| HIV | CD16 | Negative | Mice | ^11^ |
|  | CD57 | Negative | Mice | ^11^ |
|  | KIR2DL1 | Negative | Mice | ^11^ |
|  | KIR2DL5 | Negative | Mice | ^11^ |
|  | CD2 | Positive | Mice | ^11^ |
|  | CD62L | Positive | Mice | ^11^ |
|  | NKG2A | Positive | Mice | ^11^ |
|  | CXCR6 | Positive | Mice | ^12^ |
|  | CD94 | Positive | Human | ^13^ |
|  | CD56 | Positive | Human | ^13^ |
|  | TCF7 | Positive | Human | ^13^ |
|  | NKG2C | Positive | Human | ^13^ |
| VZV | CD56 | Positive | Human | ^11^ |
|  | CXCR6 | Positive | Human | ^11^ |
|  | NKG2D | Positive | Human | ^11^ |
|  | CD69 | Positive | Human | ^11^ |
|  | CD62L | Negative | Human | ^11^ |
| Vaccinia | Thy1 | Positive | Mice | ^14^ |
|  | KLRG1 | Positive | Mice | ^14^ |
|  | CD69 | Positive | Mice | ^14^ |
| Influenza | CD56^*^ | Negative | Human | ^15^ |
|  | NKp46^**^ | Positive | Human | ^15^ |
|  | CD49a | Positive | Mice | ^16^ |
|  | CD49b | Negative | Mice | ^16^ |

CMV: Cytomegalovirus; HBV: Hepatitis B virus; EBV: Epstein-Barr virus; HIV: Human Immunodeficiency Virus; VZV: Varicella Zoster Virus; KLRG: Killer Cell Lectin-like Receptor G; CD: Cluster of Differentiation; NKG2: Natural Killer group 2; KIR: Killer cell Immunoglobulin-like Receptor; CXCR: C-X-C chemokine receptor; TCF: Transcription factor; Thy: Thymocyte differentiation antigen.

^*^CD56 serves as a negative marker not due to the complete absence of expression, but because its expression is low, corresponding to the CD56^dim^ NK cell subset.

^**^This marker is indicative of intracellular expression.

**Table S3. 28-colour panel for high-dimensional flow cytometry analysis**

| **Marker** | **Conjugate** | **Peak channel^1^** | **Staining type** |
| --- | --- | --- | --- |
| CD62L (L-Selectin) | BUV395 | UV2 | Cell surface |
| CD337 (NKp30) | BUV496 | UV7 | Cell surface |
| CD223 (LAG-3) | BUV563 | UV9 | Cell surface |
| CD314 (NKG2D) | BUV615 | UV10 | Cell surface |
| CD279 (PD-1) | BUV661 | UV11 | Cell surface |
| CD226 (DNAM-1) | BUV737 | UV14 | Cell surface |
| CD56 | BUV805 | UV16 | Cell surface |
| CD49a | BV421 | V1 | Cell surface |
| CD158B2 (KIR2DL3) | BV480 | V5 | Cell surface |
| CD329 (Siglec-9) | BV605 | V10 | Cell surface |
| A^*^02:01_HBpolAg_ (GLSRYVARL) | Biotin | / | Cell surface |
| BD Horizon Streptavidin | BV711 | V13 | Cell surface |
| CD96 | BV786 | V15 | Cell surface |
| FcεR1γ | FITC | B2 | Intracellular |
| CD197 (CCR7) | RB545 | B3 | Cell surface |
| CD253 (TRAIL) | BB630-P2 | B6 | Intracellular |
| CD159c (NKG2C) | RB705 | B9 | Cell surface |
| CD336 (NKp44) | RB780 | B14 | Cell surface |
| A^*^02:01_HBsAg_ (FLLTILTI) | PE | YG1 | Cell surface |
| KLRG1 | PE-CF594 | YG3 | Cell surface |
| CD159a (NKG2A) | PE-Cy5 | YG5 | Cell surface |
| CD366 (TIM3) | PE-Cy5.5 | YG6 | Cell surface |
| CD158d (KIR2DL4) | PE-Cy7 | YG9 | Intracellular |
| TIGIT | PE-Fire 810 | YG10 | Cell surface |
| A^*^02:01_HBcAg_ (FLPSDFFPSV) | APC | R1 | Cell surface |
| CD3 | R718 | R4 | Cell surface |
| CD45 | cFluor-R780 | R7 | Cell surface |
| CD16 | APC-Fire 810 | R8 | Intracellular |
| Live Dead | VDR | R7 | Viability |

APC, allophycocyanin; BB, Brilliant Blue; BUV, Brilliant Ultraviolet; BV, Brilliant Violet; CCR7, C-C chemokine receptor 7; CD, cluster of differentiation; DNAM-1, DNAX accessory molecule-1; FcεR1γ, Fc epsilon receptor I gamma chain; FITC, fluorescein isothiocyanate; HBcAg, hepatitis B core antigen; HBpolAg, hepatitis B polymerase antigen; HBsAg, hepatitis B surface antigen; KIR, killer cell immunoglobulin-like receptor; KLRG1, killer cell lectin-like receptor G1; LAG-3, lymphocyte activation gene 3; NKG2A, natural killer group 2 member A; NKG2C, natural killer group 2 member C; NKG2D, natural killer group 2 member D; NKp30, natural cytotoxicity triggering receptor 3; NKp44, natural cytotoxicity triggering receptor 2; PD-1, programmed cell death protein 1; PE, phycoerythrin; Siglec-9, sialic acid-binding immunoglobulin-like lectin 9; TIGIT, T cell immunoreceptor with immunoglobulin and immunoreceptor tyrosine-based inhibitory motif domains; TIM-3, T cell immunoglobulin and mucin domain-containing protein 3; TRAIL, tumour necrosis factor-related apoptosis-inducing ligand; VDR, viability dye reagent.

^1^Peak channel corresponds to the detector in the full-spectrum flow cytometer Cytek Aurora

**Table S4. List of genes for NK and T cell module score**

| **NK cell module score** | **T cell module score** |
| --- | --- |
| NKG7 | CD3D |
| GNLY | CD3E |
| PRF1 | CD3G |
| GZMB | TRAC |
| GZMH | TRBC1 |
| KLRD1 | TRBC2 |
| KLRF1 | CD247 |
| FCGR3A | LCK |
| TYROBP |  |
| NCAM1 |  |
