## Supplementary material for "Peptide-HLA binding identifies heterogeneous antigen-specific memory natural killer targeting hepatitis B virus": CTAT table that contains all the materials, softwares and cell lines used in this study.

CTAT methods

1.1 **Antibodies**

| **Name** | **Citation** | **Supplier** | **Cat no.** | **Clone no.** |
| --- | --- | --- | --- | --- |
| Human anti-human CD56-FITC |  | Miltenyi Biotec | 130-114-549 | REA196/NCAM16.2 |
| Mouse anti-human CD3-BUV395 |  | BD Biosciences | 563548 | UCHT-1 |
| Mouse anti-human CD11c-PE |  | BioLegend | 337206 | Bu15 |
| Mouse anti-human CD19-PE |  | BioLegend | 392506 | 4G7 |
| Mouse anti-human CD107a-APC |  | Biolegend | 328620 | H4A3 |
| Mouse anti-human HLA-A2-APC |  | BioLegend | 343308 | BB7.2 |
| Rabbit anti-HBcAg antibody |  | Cell Marque | 216A-16-RUO | Polyclonal |
| Rabbit anti-EpCAM antibody |  | Abcam | ab71916 | Polyclonal |
| Goat anti-rabbit IgG-Alexa Fluor 546 |  | Invitrogen | A-11035 | Polyclonal |
| Goat anti-rabbit IgG-Alexa Fluor 488 |  | Invitrogen | A-11008 | Polyclonal |
| Mouse anti-human CD62L (L-Selectin)-BUV395 |  | BD OptiBuild | 740301 | DREG-56 |
| Mouse anti-human CD337 (NKp30)-BUV496 |  | BD OptiBuild | 750511 | P30-15 |
| Mouse anti-human CD223 (LAG-3)-BUV563 |  | Invitrogen | 365-2239-42 | 3DS223H |
| Mouse anti-human CD314 (NKG2D)-BUV615 |  | BD OptiBuild | 751232 | 1D11 |
| Mouse anti-human CD279 (PD-1)-BUV661 |  | BD Horizon | 569246 | EH12.1 |
| Mouse anti-human CD226 (DNAM-1)-BUV737 |  | BD OptiBuild | 748428 | DX11 |
| Mouse anti-human CD56-BUV805 |  | BD OptiBuild | 749086 | NCAM16.2 |
| Mouse anti-human CD49a-BV421 |  | BD OptiBuild | 742357 | SR84 |
| Mouse anti-human CD158B2 (KIR2DL3)-BV480 |  | BD OptiBuild | 746573 | DX27 |
| Mouse anti-human CD329 (Siglec-9)-BV605 |  | BD OptiBuild | 743365 | E10-286 |
| Mouse anti-human CD96-BV786 |  | BD OptiBuild | 753720 | NK92.39.RMAB |
| Rabbit anti-human FcεR1γ-FITC |  | Milli-Mark | FCABS400F | Polyclonal |
| Mouse anti-human CD197 (CCR7)-RB545 |  | BD Horizon | 569271 | RB545 2-L1-A |
| Mouse anti-human CD253 (TRAIL)-BB630-P2 |  | BD (Custom) | 624294 | RIK-2 |
| Mouse anti-human CD159c (NKG2C)-RB705 |  | BD OptiBuild | 756941 | RB705 |
| Mouse anti-human CD336 (NKp44)-RB780 |  | BD Horizon | 569203 | P44-8 |
| Mouse anti-human KLRG1-PE-CF594 |  | BD Horizon | 568657 | Z7-205.RMAB |
| Mouse anti-human CD159a (NKG2A)-PE-Cy5 |  | BioLegend | 375112 | S19004C |
| Mouse anti-human CD366 (TIM3)-PE-Cy5.5 |  | Invitrogen | 35-3109-42 | F38-2E2 |
| Mouse anti-human CD158d (KIR2DL4)-PE-Cy7 |  | Invitrogen | MA5-38751 | 33 |
| Mouse anti-human TIGIT-PE-Fire 810 |  | BioLegend | 372745 | A15153G |
| Mouse anti-human CD3-R718 |  | BD Horizon | 566953 | UCHT1 |
| Mouse anti-human CD45-cFluor-R780 |  | Cytek Biosciences | R7-20133 | 2D1 |
| Mouse anti-human CD16-APC-Fire 810 |  | BioLegend | 302074 | 3G8 |
| AbSeq Oligo Mouse Anti-Human CD56 |  | BD AbSeq | 940380 | B159 |
| AbSeq Oligo Mouse Anti-Human CD16 |  | BD AbSeq | 940006 | 3G8 |
| AbSeq Oligo Mouse Anti-Human CD3 |  | BD AbSeq | 940000 | SK7 |
| AbSeq Oligo Mouse Anti-Human CD4 |  | BD AbSeq | 940304 | RPA-T4 |
| AbSeq Oligo Mouse Anti-Human CD8 |  | BD AbSeq | 940003 | RPA-T8 |
| AbSeq Oligo Mouse Anti-Human NKG2D |  | BD AbSeq | 940061 | 1D11 |
| AbSeq Oligo Mouse Anti-Human CD94 |  | BD AbSeq | 940081 | HP-3D9 |
| AbSeq Oligo Mouse Anti-Human KLRG1 |  | BD AbSeq | 460311 | Z7-205.RMAB |
| AbSeq Oligo Mouse Anti-Human LAG-3 |  | BD AbSeq | 940080 | T47-530 |
| AbSeq Oligo Mouse Anti-Human TIM-3 |  | BD AbSeq | 940066 | 7D3 |
| AbSeq Oligo Mouse Anti-Human PD-1 |  | BD AbSeq | 940015 | EH12.1 |
| AbSeq Oligo Mouse Anti-Human TIGIT |  | BD AbSeq | 940523 | TGMAB-2 |
| Mouse anti-human CD3-PE-Cy7 |  | BioLegend | 317334 | OKT3 |
| Mouse anti-human CD8a-PerCP |  | BioLegend | 300922 | HIT8a |
| Mouse Anti-Human TCR αβ-BUV737 |  | BD Horizon | 613014 | T10B9 |
| Mouse Anti-Human γδ TCR-BUV615 |  | BD Horizon | 751308 | 11F2 |

1.2 **Cell lines**

| **Name** | **Citation** | **Supplier** | **Cat no.** | **Passage**  **no.** | **Authentication**  **test method** |
| --- | --- | --- | --- | --- | --- |
| K562 |  | ATCC | CCL-243 |  |  |
| HepG2-NTCP |  | Gift from Prof Thomas Tu |  |  |  |
| HepAD38 |  | Gift from Prof Thomas Tu |  |  |  |

1.3 **Organisms**

| **Name** | **Citation** | **Supplier** | **Strain** | **Sex** | **Age** | **Overall n number** |
| --- | --- | --- | --- | --- | --- | --- |

1.4 **Sequence based reagents**

| **Name** | **Sequence** | **Supplier** |
| --- | --- | --- |
| AbSeq Oligo Mouse Anti-Human CD56 | TGTCGGCGCGTAGTGAAGTCGTTATAATGCAGAGGT | BD AbSeq |
| AbSeq Oligo Mouse Anti-Human CD16 | TAAATCTAATCGCGGTAACATAACGGTGGGTAAGGT | BD AbSeq |
| AbSeq Oligo Mouse Anti-Human CD3 | AAAGGTAGAGTGTATTGACGTCGGTGTAGGTTGATT | BD AbSeq |
| AbSeq Oligo Mouse Anti-Human CD4 | AATGTGCGGCGGTGTATATGATCGAGTCCAACGTCT | BD AbSeq |
| AbSeq Oligo Mouse Anti-Human CD8 | TGATTGGGTACGCGCTTGGCTTATATAGTCGGGTCT | BD AbSeq |
| AbSeq Oligo Mouse Anti-Human NKG2D | TTGAAATGCGATGAGACGTAGAGCGATGTAGGTAGC | BD AbSeq |
| AbSeq Oligo Mouse Anti-Human CD94 | GAGGTTAGGATAGGTGTACGGGTCGAGTTGAATTCT | BD AbSeq |
| AbSeq Oligo Mouse Anti-Human KLRG1 | TGAATGGTGCGTAAATATGAATCGTGAGGTAACTGC | BD AbSeq |
| AbSeq Oligo Mouse Anti-Human LAG-3 | CGGCATGAATTAGGCGAGACTTAGTATACGAGCTGG (AHS0018) | BD AbSeq |
| AbSeq Oligo Mouse Anti-Human TIM-3 | TAGGTAGTAGTCCCGTATATCCGATCCGTGTTGTTT | BD AbSeq |
| AbSeq Oligo Mouse Anti-Human PD-1 | ATGGTAGTATCACGACGTAGTAGGGTAATTGGCAGT | BD AbSeq |
| AbSeq Oligo Mouse Anti-Human TIGIT | AGAGGGTTTAGTCAAGGTCGTGCGTATAGTTCAGGT | BD AbSeq |

1.5 **Biological samples**

| **Description** | **Source** | **Identifier** |
| --- | --- | --- |
| Liver resections | Human |  |
| Primary peripheral blood NK cells | Human |  |
| Primary peripheral blood B cells | Human |  |
| Primary peripheral blood monocytes | Human |  |

1.6 **Deposited data**

| **Name of repository** | **Identifier** | **Link** |
| --- | --- | --- |

1.7 **Software**

| **Software name** | **Manufacturer** | **Version** |
| --- | --- | --- |
| R | R Foundation for Statistical Computing | 4.6.1 |
| RStudio | Posit Software, PBC formerly RStudio, PBC Boston, MA, USA | 2026.06.0+242 “Blue Plumbago” |
| SpectroFlo | Cytek Biosciences, Fremont, CA, USA | 4.0.3 |
| FlowJo | BD Biosciences, Ashland, OR, USA | 10.8.1 |
| Spectre | ImmuneDynamics https://github.com/ImmuneDynamics/Spectre | v1.3.0 |
| Seurat | Satija Lab https://github.com/satijalab/seurat | 5.5.1 |
| scDblFinder | Pierre-Luc Germain https://github.com/plger/scDblFinder | 1.26.7 |
| SingleCellExperiment | Aaron Lun https://github.com/drisso/SingleCellExperiment/graphs/contributors?from=27%2F06%2F2026 | 1.34.0 |
| edgeR | Gordon K Smyth group https://github.com/SmythLab/edgeR | 4.10.1 |
| limma | Gordon K Smyth group https://github.com/cran/limma | 3.68.4 |
| clusterProfiler | Guangchuang YU https://github.com/YuLab-SMU/clusterProfiler | 4.20.0 |
| org.Hs.eg.db | Marc Carlson  https://github.com/ruby-on-bioc/org.Hs.eg.db | 3.23.1 |
| msigdbr | Igor Dolgalev https://github.com/igordot/msigdbr | 26.1.1 |
| biomaRt | Steffen Durinck https://github.com/Huber-group-EMBL/biomaRt | 2.68.0 |
| scRNAtoolVis | Junjun Lao https://github.com/junjunlab/scRNAtoolVis | 0.1.0 |
| ComplexHeatmap | Zuguang Gu https://github.com/jokergoo/ComplexHeatmap | 2.28.0 |
| dplyr | Hadley Wickham https://github.com/tidyverse/dplyr | 1.2.1 |
| tidyr | Hadley Wickham https://github.com/tidyverse/ tidyr | 1.3.1 |
| ggplot2 | Hadley Wickham https://github.com/tidyverse/ggplot2 | 4.0.3 |
| ggpubr | Alboukadel Kassambara https://github.com/kassambara/ggpubr | 1.0.0 |
| rstatix | Alboukadel Kassambara https://github.com/kassambara/ggpubr | 1.1.0 |
| ggrepel | Kamil Slowikowski https://github.com/slowkow/ggrepel | 0.9.8 |
| patchwork | Thomas Lin Pedersen https://github.com/thomasp85/patchwork | 1.3.2 |
| data.table | data.table GitHub Repository  https://github.com/rdatatable/data.table | 1.18.4 |
| Matrix | Douglas Bates  https://github.com/cran/Matrix | 1.7-5 |

1.8 **Other (e.g. drugs, proteins, vectors etc.)**

| BD Horizon Streptavidin-BV711 | BD Horizon | 563262 |
| --- | --- | --- |
| Dulbecco's Phosphate Buffered Saline (DPBS) | Sigma-Aldrich | D8537 |
| Penicillin-Streptomycin (10,000 U/ml) | Gibco | 15140163 |
| Tetracycline hydrochloride | Sigma-Aldrich | T7660 |
| Fetal Bovine Serum | Sigma-Aldrich | F0926 |
| Ficoll® Plaque Plus (Ficoll) | Cytiva | 17-1440-03 |
| Roswell Park Memorial Institute (RPMI) 1640 media w/L-Glutamine | Lonza Bioscience | 1875119 |
| Dulbecco’s Modified Eagle Medium (DMEM) | Gibco | 11965-118 |
| Human NK cell isolation kit | Miltenyi Biotec | 130-092-657 |
| Human CD14 Microbeads | Miltenyi Biotec | 130-050-201 |
| Human CD19 Microbeads | Miltenyi Biotec | 130-050-301 |
| Human CD45 Mircobeads | Miltenyi Biotec | 130-045-801 |
| TrypLE express | Gibco | 12604021 |
| Fc receptor (FcR) Blocking Reagent | Miltenyi Biotech | 130-059-901 |
| Fixable Viability Stain 700 (FVS700) | BD Biosciences | 564997 |
| ViaDye Red (VDR) Fixable Viability Dye | Cytek Biosciences | R7-60008 |
| BD Pharmingen 4′,6-diamidino-2-phenylindole (DAPI) Solution | BD Biosciences | 564907 |
| Ethylenediaminetetraacetic acid (EDTA) | Sigma-Aldrich | E9884-100 g |
| BD CompBeads Anti-Mouse Ig, k/Negative Control Compensation Particles Set | BD Biosciences | 552843 |
| UltraComp eBeads Compensation Beads | Invitrogen | 01-2222-42 |
| ArC Amine Reatic Compensation Bead Kit | Invitrogen | A10346 |
| UltraPure Distilled Water | Invitrogen | 10977-015 |
| BD Horizon Brilliant Stain Buffer Plus | BD Biosciences | 568264 |
| BD Cytofix/Cytoperm Fixation/Permeabilization Kit | BD Biosciences | 554714 |
| Polyethylene glycol (PEG) 8000, Molecular Biology Grade | Promega | V3011 |
| Xfect Protein Transfection Reagent | Takara | 631323 |
| CellTrace Violet Cell Proliferation Kit | Invitrogen | C34557 |
| Dimethyl sulfoxide (DMSO) | Supelco | 1029502500 |
| autoMACS Running Solution | Miltenyi Biotech | 130-091-221 |
| autoMACS Washing Solution | Miltenyi Biotech | 130-092-987 |
| SMART-Seq mRNA LP (with UMIs) | Takara | 634765 |
| Unique Dual Index Kit (1-96) | Takara | 634752 |
| DNase I | Invitrogen | EN0521 |
| Collagenase Type IV | Gibco | 17104019 |
| Corning Collagen I, Rat Tail, 100mg | Corning | 354236 |
| A*02:01 Negative-PE pentamer | ProImmune | FN01-2A-G |
| A*02:01HBsAg (FLLTILTI)-PE pentamer | ProImmune | F27-2A-G |
| A*02:01HBcAg (FLPSDFFPSV)-APC pentamer | ProImmune | F23-4A-G |
| A*02:01HBpolAg (GLSRYVARL)-PE pentamer | ProImmune | F778-2A-G |
| A*02:01HBpolAg (GLSRYVARL)-Biotin pentamer | ProImmune | F778-1A-G |
| A*02:01HBpolAg (GLSRYVARL)-FITC tetramer | Creative Biolabs | MHC-CN0787 |
| E*01:01UL40 (VMAPRTLIL)-BV421 | Creative Biolabs | MHC-LC1330 |
| A*02:01HBsAg (WLSLLVPFV)-Biotin pentamer | ProImmune | F31-1A-G |
| BD Rhapsody™ WTA Reagent Kit – 8 pack | BD Rhapsody | 666620 |
| BD™ Hu Single Cell Sample Multiplexing Kit | BD | 633781 |
| Human Anti-Hepatitis B Virus Surface Antibody ELISA Kit | Antibodies.com | A326611 |
| Human Hepatitis B Virus Surface Antigen ELISA Kit | Antibodies.com | A326612 |
